# Scalable genotype-phenotype mapping of somatic clones in hundreds of thousands of single cells

**DOI:** 10.64898/2026.12.11.773354

**Authors:** Joe Pelt, Elliot O. Eton, Abigail G. Thress, Josephine D. Kahn, Anders Rasmussen, Tamara Prieto, Hui Yang, Guillermo Garcia-Manero, John Zinno, Catherine Potenski, Mandeep Singh, Ivan Raimondi, Dan A. Landau

**Affiliations:** Department of Systems and Computational Biomedicine; Sandra and Edward Meyer Cancer Center, Weill Cornell Medicine, New York, NY, USA; Tri-Institutional MD-PhD Program, Weill Cornell Medicine, Rockefeller University, Memorial Sloan Kettering Cancer Center, New York, NY, USA; New York Genome Center, New York, NY, USA; Leukemia Service, Department of Medicine, Memorial Sloan Kettering Cancer Center, New York, NY, USA; Section of MDS, Department of Leukemia, Division of Cancer Medicine, The University of Texas MD Anderson Cancer Center, Houston, TX, USA; Westmead Institute for Medical Research, Westmead, Sydney, NSW, Australia

## Abstract

Somatic driver mutations are pervasive in normal human tissues, where the clones they drive predispose to cancer and inflammatory disease. Defining how such a mutation changes the cells that carry it requires reading genotype and phenotype in the same cell, and at scale. Clones are often small and their cells are distributed across many cell states, and so resolving mutation-associated phenotypes demands hundreds of thousands of cells. Here, we present GoTHaM (Genotyping of Targeted Hotspots and Messenger RNA), which couples targeted amplification of genomic loci with whole-transcriptome capture inside semipermeable capsules and barcodes both through iterative in-capsule PCR-based combinatorial indexing. Genotypes are read directly from genomic DNA at multiple loci per cell, independent of target gene expression. Because the genomic amplicons are retained within each capsule, GoTHaM also enables flow sorting of capsules according to genotype, even down to a single nucleotide variant, through rolling circle amplification (RCA) of fluorescently labeled, genotype-specific probes, enabling enrichment of mutant cell populations. In a primary blood sample with an input *TET2* variant allele frequency (VAF) of 1.65%, genotype sorting increased the mutant-cell fraction approximately 10-fold relative to the combined unsorted and RCA-negative reference. We applied GoTHaM to 588,934 peripheral blood cells from four individuals with *TET2*-mutant clonal hematopoiesis, genotyping 86.8% of cells, including three independent *TET2*-mutant clones in a single individual. Across clones and individuals, *TET2*-mutant cells were enriched in myeloid and dendritic lineages and depleted from T cells. Within lineages, mutant cells were associated with less mature states: classical over non-classical monocytes, transitional and naive over memory B cells, and CD56bright-like and intermediate-like NK cells over CD56dim-like NK cells, linking *TET2* mutations to disruption in effector cell maturation. Within the monocyte lineage, mutant cells also upregulated an *IL1B*-centered TNFα/NF-κB program, recapitulating the inflammatory signature that matches the pathways linking *TET2*-mutant clonal hematopoiesis to cardiovascular disease. GoTHaM provides a general framework for mapping somatic genotypes to cellular phenotypes at large scale, opening the way to define how driver mutations in normal tissues shape cell fate and disease risk.

---

Every human is a genetic mosaic. From the first cell divisions of embryogenesis onward, cells acquire somatic mutations, and the rare mutations that confer a selective advantage can drive clonal expansions throughout normal tissues. By middle age, the esophagus, skin, colon, liver, pancreas, endometrium and blood harbor clones carrying canonical cancer driver mutations (1–4). It is now becoming clear that the consequences of somatic mosaicism extend beyond cancer, contributing to diverse human diseases. For example, in the hematopoietic system, the age-associated expansion of clones carrying leukemia-associated driver mutations gives rise to clonal hematopoiesis (CH), which is associated with increased cardiovascular risk and inflammatory disease (4,5). Despite their biological and clinical importance, understanding how these mutations alter cellular function has remained technically challenging. Mutant cells coexist with wild-type cells across heterogeneous cell populations, requiring approaches that directly link somatic genotype to transcriptional phenotype at sufficient scale to resolve mutation-associated cellular states.

In the blood, a mutation acquired in a hematopoietic stem cell is inherited by progeny spanning myeloid, lymphoid and dendritic lineages, each with its own regulatory context. TET2 shows how strongly this context matters. In mice, *Tet2* loss impairs germinal center exit in B cells (6,7), while it drives IL-1β-dependent inflammation in macrophages that accelerates atherosclerosis (8). In human clonal hematopoiesis, mutant progenitors show attenuated inflammatory responses (9), and mutant mature cells show cell-type-specific inflammatory programs (10). The same mutation can therefore change how a clone is selected and affect the function of its descendants in different, even opposing, ways depending on cell state. Distinguishing these effects requires reading genotype and phenotype in the same cell.

Mapping somatic genotype to cellular phenotype in single cells at scale requires three key technical capabilities. First, genotype must be read from genomic DNA, because many driver genes, including *TET2*, are expressed too variably to be genotyped reliably from RNA (11,12). Second, phenotype must be read from the whole transcriptome, so that cell states are defined without prior assumptions. Third, these measurements must scale to very large numbers of cells, because studying rare mutations within rare cell populations requires substantial sampling. For example, a heterozygous mutation present at 1% variant allele frequency (VAF) marks ~2% of cells; within a lineage comprising 0.5% of circulating blood cells, mutant cells would number roughly only one for every 10,000 cells profiled. Single-cell DNA–RNA methods have matured considerably (11,13–19), with different technical trade-offs including genotype source, transcriptome coverage, and throughput (Table 1).

**Table 1.** Single-cell methods linking somatic genotype to transcriptome.

| **Method (ref)** | **Year** | **Partitioning** | **Genotype source** | **Genotype from gDNA** | **Variant class** | **Transcriptome** | **Cells per experiment** | **Genotype-directed sorting** |
|---|---|---|---|---|---|---|---|---|
| **Genotype from RNA** |  |  |  |  |  |  |  |  |
| Smart-seq2 variant calling (20,21) | 2014 | Plate | Expressed transcripts | No | SNV, indel | Full-length | 10<sup>2</sup> | No |
| GoT (11) | 2019 | Droplet | Targeted cDNA | No | SNV, indel | 3′ counting | 10<sup>3</sup>–10<sup>4</sup> | No |
| van Galen et al. (22) | 2019 | Nanowell | Targeted cDNA | No | SNV, indel | 3′ counting | 10<sup>3</sup> | No |
| Petti et al. (23) | 2019 | Droplet | Expressed transcripts | No | SNV, indel | 5′ counting | 10<sup>3</sup>–10<sup>4</sup> | No |
| scRNA + RRBS (24) | 2019 | Plate | Targeted cDNA | No | SNV (+ methylation) | Full-length | 10<sup>2</sup> | No |
| Nam et al. (GoT + methylation) (25) | 2022 | Plate | Targeted cDNA | No | SNV (+ methylation) | 3′ counting | 10<sup>2</sup>–10<sup>3</sup> | No |
| GoT-Splice (26) | 2023 | Droplet | Targeted cDNA, long-read | No | SNV, indel | 3′ + full-length long-read | 10<sup>3</sup>–10<sup>4</sup> | No |
| mtDNA variants from scRNA-seq (27) | 2019 | Plate, droplet | Mitochondrial transcripts | No | mtDNA variants (lineage) | Full-length, 3′ counting | 10<sup>2</sup>–10<sup>4</sup> | No |
| MAESTER (28) | 2022 | Droplet | Enriched mitochondrial transcripts | No | mtDNA variants (lineage) | 3′ counting | 10<sup>3</sup>–10<sup>4</sup> | No |
| **Genotype from targeted gDNA** |  |  |  |  |  |  |  |  |
| TARGET-seq (14) | 2019 | Plate | Targeted gDNA and cDNA | Yes | SNV, indel | Full-length | 10<sup>2</sup>–10<sup>3</sup> | No |
| SDR-seq (17) | 2025 | Droplet | Targeted gDNA | Yes | SNV, indel | Targeted panel | 10<sup>3</sup>–10<sup>4</sup> | No |
| scG2P (16) | 2026 | Droplet | Targeted gDNA | Yes | SNV, indel | Targeted panel | 10<sup>3</sup>–10<sup>4</sup> | No |
| GoT-ChA (29) | 2024 | Droplet | Targeted gDNA | Yes | SNV, indel | None (chromatin accessibility ± surface protein [ASAP]) | 10<sup>3</sup>–10<sup>4</sup> | No |
| **GoTHaM** | **2026** | **Capsule, split-pool PCR** | **Targeted gDNA** | **Yes** | **SNV, indel** | **3′ counting** | **10<sup>5</sup>** | **Yes** |

Here, we present GoTHaM (Genotyping of Targeted Hotspots and Messenger RNA), which meets all three requirements for single-cell genotype-to-phenotype mapping, adding a fourth capability: genotype-directed sorting followed by joint single-cell genomic genotyping and transcriptome profiling. GoTHaM uses semipermeable capsule technology (30,31), which enables repeated thermocycling while retaining both genomic DNA and cDNA. This allows each round of combinatorial indexing to be a PCR. Because the amplified loci stay inside the capsule, a single nucleotide variant (SNV) can be amplified, generating copies of the mutant allele that can serve as substrates for SNV-specific fluorescence by mutation-specific padlock probes and rolling circle amplification (RCA). Capsules carrying the target mutation can then be flow-sorted before library preparation and sequencing. We applied GoTHaM to 588,934 peripheral blood cells from individuals with *TET2*-mutant clonal hematopoiesis, mapping mutant cells across immune lineages and states and identifying state-specific transcriptional programs. We then sorted on a single *TET2* nonsense variant. This raised the fraction of mutant cells from 3.7% of unsorted cells to 28.5% of sorted cells, an approximately 7.7-fold enrichment, without loss of transcriptome quality. Together, these capabilities make it possible to measure, in primary human tissue, both how somatic driver mutations are selected and how they reshape the function of the cells that carry them.

## RESULTS

### GoTHaM allows for multiplexed genomic and transcriptomic profiling in semipermeable capsules

Combinatorial indexing scales to hundreds of thousands of cells (32,33), making it a natural starting point. Its standard chemistry, however, barcodes by ligation, which tags each molecule without amplifying it. In the ligation-based run with targeted genotyping, median recovery was 555 UMIs and 396 genes per cell (Fig. S1A). Barcoding by PCR instead would amplify and index in the same step, but the 95°C denaturation it requires destroys fixed cells and releases their contents. We reasoned that if the cell could not survive thermocycling, a different compartment could. Semipermeable capsules provide one: their shells retain genomic DNA and cDNA through repeated heating while letting primers and enzymes pass freely. The capsule, rather than the cell, thus becomes the unit of indexing. In GoTHaM, single cells are encapsulated, lysed and reverse transcribed within capsules, which retain genomic DNA alongside the newly synthesized cDNA. After preamplification of cDNA and targeted genomic loci, capsules undergo three rounds of PCR-based combinatorial indexing, with an optional fourth round for high-throughput experiments. Between rounds, capsules are pooled, washed and redistributed (Fig. 1A). Each round extends the barcode on both readouts, so the final barcode combination links each cell’s genotype to its transcriptome.

**Fig. 1.**
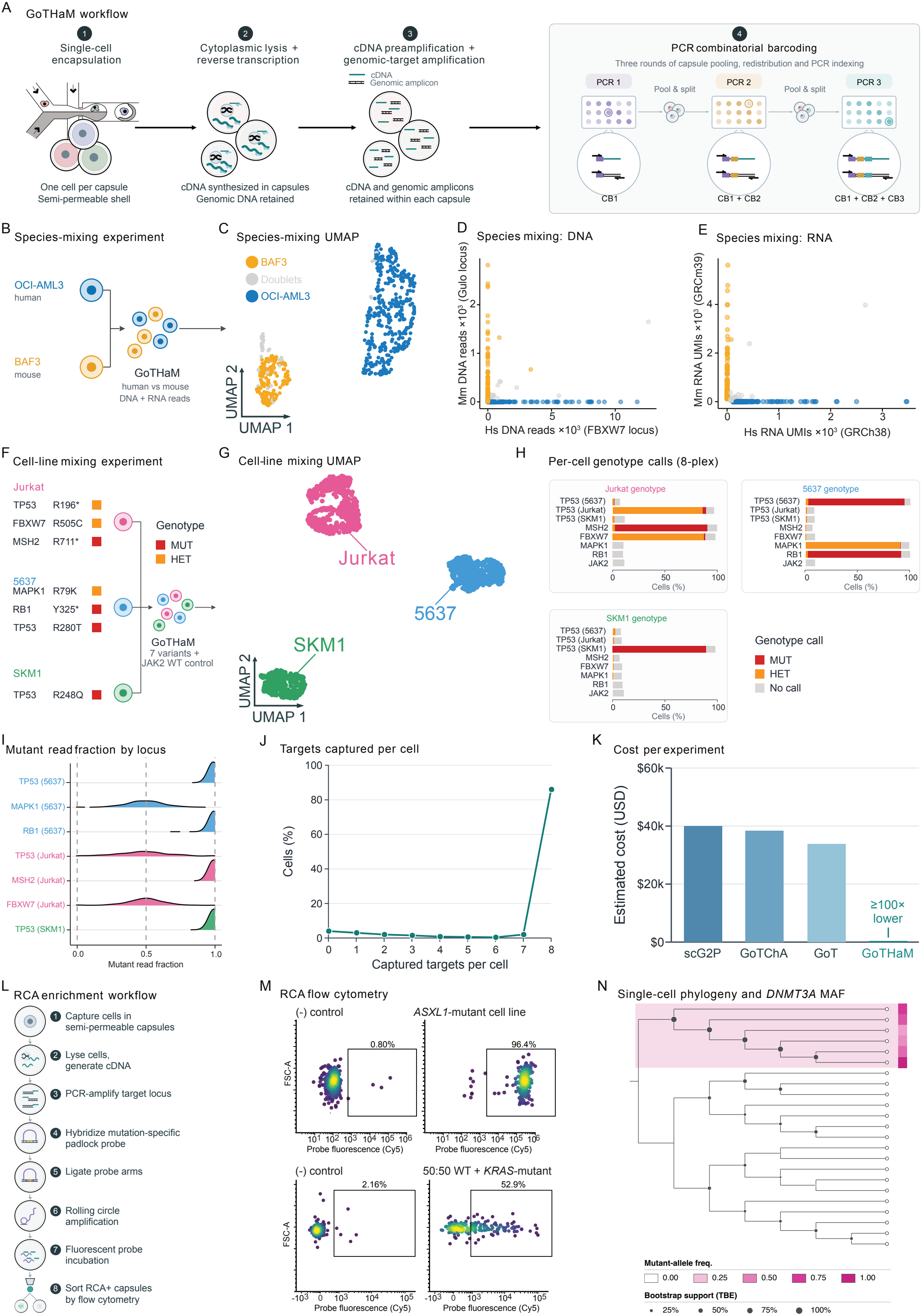
GoTHaM combines PCR indexing with multiplexed genomic and transcriptomic readouts. (A) Workflow showing single-cell encapsulation, cytoplasmic lysis and reverse transcription, cDNA preamplification with targeted genomic amplification, and three rounds of pooling, redistribution and PCR indexing. (B) Human OCI-AML3 and mouse BaF3 species-mixture design. (C) Transcriptomic embedding of the mixture (D) Human *FBXW7* and mouse *Gulo* genomic-read distributions. (E) RNA molecules assigned to human GRCh38 and mouse GRCm39 references. (F) Three-cell-line mixture and targeted variant panel: Jurkat *TP53* R196*, *FBXW7* R505C and *MSH2* R711*; 5637 *MAPK1* R79K, *RB1* Y325* and *TP53* R280T; SKM1 *TP53* R248Q; and a *JAK2* wild-type control. (G) Transcriptomic embedding of the cell-line mixture. (H) Per-cell genotype-call summaries by cell line for mutant (MUT), heterozygous (HET), wild-type (WT; unshaded), or no call. (I) Mutant read fractions at the targeted loci. (J) Distribution of the number of targets captured per cell. (K) Estimated costs per experiment for the compared implementations. (L) Mutation-directed padlock recognition, ligation, RCA and fluorescence-based capsule sorting. (M) Upper panels show negative-control and *ASXL1*-mutant-cell-line fluorescence distributions, with 0.80% and 96.4% of events in the indicated gates. Lower panels show the additional negative control and the 50:50 wild-type and *KRAS*-mutant mixture, with 2.16% and 52.9% of events in the indicated gates. (N) Single-cell phylogenetic display with *DNMT3A* mutant-allele-fraction annotation. UMAP, uniform manifold approximation and projection; UMI, unique molecular identifier; RCA, rolling-circle amplification.

In a mixture of human OCI-AML3 and mouse BaF3 cells, RNA and genomic reads gave concordant species assignments, with a median of 99.75% of species-assigned RNA UMIs originating from the expected species. Of 552 cells in the species comparison, 42 (7.6%) had mixed-species RNA calls and 37 (6.7%) had mixed-species DNA calls (Fig. 1B–E; Fig. S1B–D). These cross-species calls do not measure total multiplets. We next assessed genotyping accuracy and multiplexing in a mixture of three human cancer cell lines, Jurkat, 5637 and SKM1. Together, these cell lines carry seven known variants: *TP53* R196*, *FBXW7* R505C, and *MSH2* R711* in Jurkat; *MAPK1* R79K, *RB1* Y325*, and *TP53* R280T in 5637; and *TP53* R248Q in SKM1. We targeted all seven variants, together with a wild-type *JAK2* locus as a coverage control (Fig. 1F). Transcriptomes separated the three cell lines (Fig. 1G), with RNA quality metrics shown in Fig. S1E. Genotype calls could therefore be scored against cell identity assigned independently of the genomic readout.

In each line, the expected variants were detected, as heterozygous or homozygous mutant calls, in 87.5-94.2% of cells (Fig. 1H). Alternate allele read fractions, calculated as alternate reads divided by total reads per cell for a given locus, matched expected zygosity, with medians of ~50% at heterozygous loci and >99% at homozygous loci (Fig. 1I). Genotyping efficiency, the fraction of cells receiving a genotype call at a given locus, ranged from 89.4% to 94.0% across the eight loci (Fig. S1F). Genotype accuracy, the fraction of calls exactly matching the expected cell-line genotype, averaged 96.4-99.1% per locus (Fig. S1F) and was 98.2% overall (Fig. S1G). All eight targets were recovered together in 88% of cells (Fig. 1J), consistently across cell lines, exceeding independent locus expectations and indicating that dropout occurs per cell rather than per target (Fig. S1H). Among observations with a genotype call at a known heterozygous locus, 40 of 1,484 (2.7%) were called wild-type (Fig. S1G). Genotype calls remained highly accurate down to 50 reads per cell per locus (Fig. S1I,J).

The advantages of PCR-based combinatorial indexing extend beyond molecular recovery to the cost of profiling large cell populations (Fig. 1K). By retaining each cell’s genomic DNA and cDNA within a separate capsule, GoTHaM allows thousands of cells to be indexed simultaneously in shared PCR reactions. Successive rounds of pooling and redistribution generate hundreds of thousands of unique barcode combinations without requiring a separate barcoding reaction for every cell. This architecture reduces the cost of scaling joint DNA–RNA profiling, supporting the study of rare mutant populations that requires analyzing large numbers of cells.

### GoTHaM enables flow sorting of capsules by single-nucleotide genotype

Yet even at this scale, studying rare mutant populations remains inefficient when most sequencing is devoted to wild-type cells. For deeper assays, such as whole-genome or methylation sequencing, the cost of sequencing wild-type cells to reach rare mutants becomes prohibitive. Enriching mutant cells before sequencing would remove this bottleneck.

To overcome this limitation, we developed a mutation-directed enrichment strategy that enables selective isolation of rare mutant cells directly within GoTHaM capsules. By exploiting the retention of amplified genomic DNA within semipermeable capsules, we first generate abundant copies of targeted genomic loci through PCR. Mutation-specific padlock probes then selectively ligate to complementary mutant sequences, forming circular templates for rolling-circle amplification (RCA). The resulting amplification products contain repeated binding sites for fluorescent reporter probes, converting the presence of a specific genomic mutation into a strong fluorescence signal. This enables mutant-containing capsules to be selectively isolated by flow cytometry for downstream molecular profiling (Fig. 1L) (34). Nucleic acid-directed cell sorting has precedent. FIND-seq encapsulates cells in agarose hydrogels and uses droplet PCR to sort cells carrying a target DNA or RNA sequence for pooled transcriptomic analysis (35,36), and STAR-FACS uses allele-specific PCR in fixed cells to sort on single-nucleotide variants for transcriptomic and chromatin profiling (37). In both, a sorted cell’s genotype is inferred from the gate. In GoTHaM, the amplified loci remain in the capsule after sorting, so each recovered cell’s genotype is sequenced together with its transcriptome, allowing enrichment and purity to be measured directly in the same cells.

We first evaluated the specificity of mutation-directed fluorescence labeling. In the *ASXL1*-mutant cell-line, 96.4% of events fell within the positive gate, compared with 0.80% in the wild-type cell line negative control (Fig. 1M, upper panels). In a 50:50 mixture of wild-type and *KRAS*-mutant cells, 52.9% of capsules were fluorescence-positive, closely matching the expected mutant fraction, compared with 2.16% in the corresponding negative control (Fig. 1M, lower panels). These results demonstrated robust fluorescence discrimination between mutant and wild-type populations, enabling selective enrichment of mutation-bearing capsules.

Beyond targeted genotyping and transcriptomic profiling, mutation-directed enrichment enables deeper molecular characterization of rare mutant populations. By isolating cells harboring a mutation of interest, GoTHaM allows downstream genome-wide analyses to be focused on populations whose molecular features would otherwise be obscured by abundant wild-type cells. To demonstrate this capability, we enriched *DNMT3A*-mutant cells from a patient peripheral blood mononuclear cells (PBMC) sample, and performed primary template-directed amplification followed by single-cell whole-genome sequencing, obtaining 23 cells for phylogenetic reconstruction (Fig. 1N). Thus, selective enrichment of mutant cells could enable detailed characterization of their clonal relationships, and genome-wide alteration landscapes.

### GoTHaM resolves *TET2*-mutant populations across blood lineages

Mutations in *TET2* are among the most common drivers of clonal hematopoiesis and are associated with increased risks of cardiovascular disease and hematologic malignancy (4,38,39). A TARGET-seq+ study of human clonal hematopoiesis linked mutant stem-cell selection to attenuated inflammatory responses, profiling 13,247 cells across 13 donors but recovering an average of only approximately 270 *TET2*-mutant cells per patient in three *TET2*-mutant cases (9). With sampling focused on stem and progenitor populations, these cell numbers limited the ability to characterize mutation-associated phenotypes across diverse and rare mature immune lineages. Indirect genotyping of peripheral-blood identified cell-type-specific inflammatory programs (10), while experimental human *TET2*-mutant models revealed distinct inflammatory responses in stem cells and myeloid progeny (12). To gain more insights into cell type-specific effects of TET2 mutants across cell populations, we applied GoTHaM to circulating immune cells at substantially greater scale, enabling direct comparisons of mutant and wild-type cells within the same donor across abundant and rare immune lineages.

To investigate the lineage-specific consequences of *TET2* mutations, we applied GoTHaM to PBMCs from four donors with varying clonal burdens (determined by bulk sequencing) and clinical contexts (Fig. 2A). Donors 1 and 3 carried single frameshift or missense *TET2* mutations, respectively, at variant allele frequencies (VAFs) consistent with conventional clonal hematopoiesis of indeterminate potential (CHIP). Donor 2 carried a low-frequency truncating *TET2* mutation (1.65% VAF), below the conventional 2% CHIP threshold, providing an opportunity to investigate mutation-associated phenotypes in smaller clones. Donor 4 had a history of Erdheim-Chester disease, a disorder associated with a high prevalence of *TET2*-mutant clonal hematopoiesis (40), and harbored three *TET2* mutations, two distinct truncating and one missense, allowing us to evaluate simultaneous genotyping of multiple variants and assessment of their clonal relationships. Together, these samples enabled us to examine mutant and wild-type cells across diverse immune lineages and a range of clonal frequencies.

**Fig. 2.**
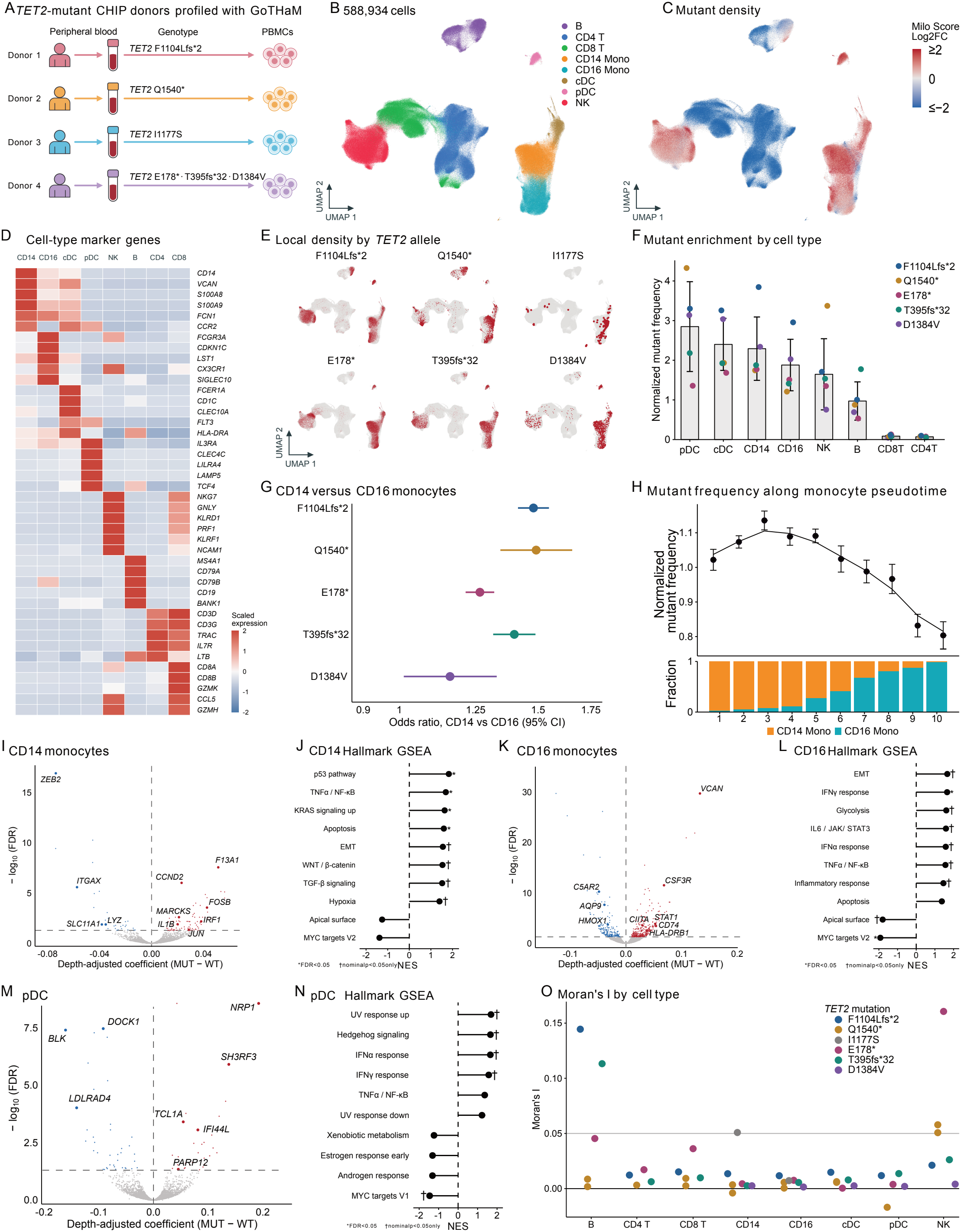
Genotype resolved profiling reveals lineage-cell associations. (A) Donor-variant assignments: Donor 1, *TET2* F1104Lfs*2; Donor 2, *TET2* Q1540*; Donor 3, *TET2* I1177S; Donor 4, *TET2* E178*, *TET2* T395fs*32 and *TET2* D1384V. Reported variant allele frequencies (VAFs) were 8.4% for Donor 1 F1104Lfs*2, 1.65% for Donor 2 Q1540*, 3.6% for Donor 3 I1177S, and 16%, <5% and <2% for Donor 4 E178*, T395fs*32 and D1384V, respectively. (B) Integrated transcriptomic map of 588,934 cells. (C) Milo neighborhood log2 fold change (mutant vs wild-type), assigned per cell. (D) Marker expression supporting broad cell-type annotations. (E) Allele-specific mutant-density maps. (F) Normalized mutant-cell frequency across annotated populations for the five displayed allele-defined comparisons. Bars show the mean across clones (+/− s.d.); points show individual clones. (G) Odds ratios with 95% confidence intervals for CD14 versus CD16 monocyte identity in mutant relative to wild-type cells, for the five indicated *TET2* variants. Odds ratios > 1 indicate overrepresentation of mutant cells in the CD14 compartment. (H) Normalized mutant-cell frequency (mean +/− s.e.m.) across the five eligible clones through monocytic differentiation pseudotime. Line, smoothed fit. CD14/CD16 composition for each decile is shown beneath. (I–L) Differential expression (I, K) and Hallmark GSEA (J, L) comparing *TET2*-mutant and wild-type CD14 (I, J) and CD16 (K, L) monocytes. (M, N) Differential expression (M) and Hallmark gene-set enrichment analysis (N) comparing *TET2*-mutant and wild-type plasmacytoid dendritic cells (pDCs). Positive differential-expression effect estimates indicate higher expression in mutant cells; positive normalized enrichment scores indicate enrichment in mutant cells. (O) Moran’s I summaries of local genotype-associated structure within the annotated cell types, computed on the expression k-nearest-neighbor graph. Gray line, I = 0.05. pDC, plasmacytoid dendritic cell; cDC, conventional dendritic cell; NK, natural killer cell; GSEA, gene set enrichment analysis. In GSEA panels, * indicates Benjamini-Hochberg FDR < 0.05 (computed across Hallmark gene sets within each population) and † indicates nominal P < 0.05 with FDR >= 0.05; each panel shows all FDR < 0.05 pathways, pathways discussed in the text, and the next strongest by P, up to ten.

After quality filtering, we recovered 588,934 cells (Fig. 2B, C; median 136,285 cells per donor, 2,496-313,868), with a median of 2,500 UMIs and 1,482 genes per cell (Fig. S2A). RNA quality varied across donors, from 5,837 UMIs and 2,501 genes per cell in Donor 3 to 1,722 UMIs and 1,097 genes per cell in Donor 2, the lowest-yield donor in the cohort. To conservatively benchmark transcriptome capture against other split-and-pool-based single-cell platforms (31,41), we hence used cells from Donor 2. At a matched sequencing depth of 20,000 reads per cell, GoTHaM recovered transcriptomes for comparison with Parse Biosciences v3, Scale Biosciences, and CapSeq (31) (Fig. S2B). Cells were embedded, clustered, and annotated using transcriptomic data alone (Fig. 2B). Canonical lineage-marker expression and comparison with the Immune Health Atlas (42) supported lineage assignments (Fig. 2D; Fig. S2C). Cell-type composition varied across donors (Fig. S2D).

Of these cells, 511,025 cells (86.8%, per-donor range 65.3-98.7%) received a confident *TET2* genotype: 442,752 wild-type (WT) cells and 68,273 mutant (MUT) cells (Fig. S2E; Methods). 650 cells from Donor 4 carried two or three *TET2* mutations (1.8% of this donor’s mutant cells), fewer than expected even under independent co-occurrence, supporting three separate clones (Fig. S2F,G). These cells likely reflect doublets or barcode collisions and were excluded from downstream analyses. Generally, genotyping efficiency was similar across cell types despite ~10-fold differences in mean *TET2* expression (Fig. S2H), consistent with genotypes being derived from genomic DNA rather than from *TET2* transcripts. Across the cohort, we used Milo to compare mutant and wild-type cell abundance in transcriptional neighborhoods (Fig. 2C; Methods). Mutant cells were distributed unevenly across mature immune lineages (Fig. 2E). Relative to each clone’s overall mutant fraction, mutant cells were overrepresented among plasmacytoid dendritic cells (pDCs; 2.85-fold), conventional dendritic cells (2.40-fold), CD14 monocytes (2.29-fold), and CD16 monocytes (1.88-fold). Mutant cells were depleted from CD8 and CD4 T cells (0.09- and 0.07-fold, respectively; Fig. 2F). The directions of enrichment were consistent across clones: each evaluated clone was enriched in each myeloid lineage and depleted from both T-cell lineages. This pattern is consistent with the myeloid bias and low representation of *TET2*-mutant cells among T cells in human clonal hematopoiesis (9,10), and with the myeloid skewing and reduced T-cell fractions observed in mouse models of *Tet2* loss (44).

Observing greater overall enrichment in CD14 than in CD16 monocytes, we next asked whether mutant representation varied by monocytic maturation state. Classical CD14 monocytes can give rise to non-classical CD16 monocytes. The former rapidly enter tissues in response to infection or injury and help replenish tissue-resident macrophages, whereas the latter patrol the vascular endothelium to help maintain its integrity (45). Single-cell proteogenomic profiling of patients with COVID-19 showed enrichment of *TET2*-mutant cells in classical and intermediate monocytes (46). However, whether *TET2* mutations systematically shift monocyte maturation in steady-state clonal hematopoiesis across clones remains unclear. Directly comparing the two compartments, we observed higher odds of carrying the mutation among CD14 than among CD16 monocytes for every evaluated clone (odds ratio 1.16-1.49; Fig. 2G). Along a CD14 to CD16 pseudotime trajectory, the normalized mutant fraction decreased between the first and last three deciles for all five evaluable clones (Fig. 2H). Together, these analyses demonstrate a consistent preferential representation of *TET2*-mutant cells in earlier monocytic states.

We then examined whether mutant cells differed transcriptionally from wild-type cells within each monocyte compartment. Among CD14 monocytes, genes more highly expressed in mutant cells were enriched for the TNFα signaling via NF-κB (NES = 1.69, FDR = 0.0040), p53 pathway, KRAS signaling, and apoptosis Hallmark gene sets (NES 1.60-1.83, FDR <= 0.024; Fig. 2I,J). A core set of immediate-early and inflammatory genes, including *IL1B, IRF1, JUN, FOS, FOSB, CCND2*, drove the enrichment of these signatures. These findings are consistent with previous evidence linking *TET2*-mutant hematopoiesis to IL-1β-dependent inflammation and altered myeloid-cell function (8,10,12).

In CD16 monocytes, genes more highly expressed among mutant cells were enriched for the interferon-γ response signature (NES = 1.65, FDR = 0.036) (Fig. 2K,L). This signal was primarily driven by STAT1 and the HLA class II transactivator CIITA and invariant chain *CD74*, along with *HLA-DRB1* and *HLA-DMA*. Related gene sets were nominally enriched, largely through shared leading-edge genes. Mutant cells also showed increased expression of canonical CD14-monocyte markers, including VCAN and CSF3R. Together, these findings suggested a shift toward an intermediate-like state characterized by increased antigen presentation. These observations are consistent with prior evidence suggesting that loss of *Tet2* in murine myeloid progenitors magnifies and lengthens cellular responses to interferon-γ, including increased MHC class II expression (47). The corresponding pattern in human mutant CD16 monocytes raises the possibility that *TET2*-mutant cells display more surface HLA class II and alter CD4+ T cell responses.

pDCs rapidly produce type I interferons in response to sensing of nucleic acids by toll-like receptors (48). TET2 contributes to this process by sustaining IRF7 expression and promoting type I interferon production (49). TET2 is likewise the most frequently mutated gene in the premalignant clones that give rise to blastic plasmacytoid dendritic cell neoplasm (BPDCN) (50–52). BPDCN arises from clonal bone marrow precursors and often presents with isolated skin tumors that carry ultraviolet (UV)-associated mutations. Interestingly, in a mouse model, *Tet2* loss has been shown to provide a survival advantage to pDCs, protecting them from death induced by UV exposure (52). Because pDCs typically comprise less than 1% of human peripheral blood mononuclear cells (53), obtaining enough cells for genotype-resolved transcriptional comparisons has been challenging. We thus asked whether *TET2* mutations are associated with changes in these programs in circulating human pDCs. GoTHaM enabled us to compare 2,345 *TET2*-mutant and 4,487 wild-type pDCs across three donors (Fig. 2M,N).

Compared to wild-type cells, mutant pDCs showed decreased expression of *BLK* and increased expression of *NRP1, TCL1A*, and the interferon-stimulated genes *IFI44L* and *PARP12*. Interferon-α and interferon-γ response signatures were nominally enriched, and MYC targets were nominally depleted; none of these pathway associations passed multiple-testing correction (Fig. 2N). Generally, these results show that GoTHaM can resolve genotypes and genotype-associated expression differences in a rare cell population.

We then asked whether mutant and wild-type cells occupied similar transcriptional states within each lineage. For each dataset, clone, and cell type, we computed Moran’s I for genotype on a nearest-neighbor expression graph of the integrated embedding (Fig. 2O). Greater positive values indicate that transcriptionally similar cells tend to share genotype. Evaluation of monocytic, dendritic, and T cell lineages revealed little genotype clustering (I < 0.05). The strongest clustering occurred in B cells (*TET2* F1104Lfs*2 in Donor 1, I = 0.14; *TET2* T395fs*32 in Donor 4, I = 0.11) and NK cells (*TET2* E178* in Donor 4, I = 0.16). These observations motivated separate B-cell and NK-cell sub-clustering to identify the states associated with mutant-cell enrichment.

### *TET2*-mutant clones show distinct subtype distributions across B and NK cell states

We re-clustered 38,803 B cells and annotated the resulting clusters as transitional, naive, unswitched- and class-switched-enriched memory, and atypical B cells based on canonical marker and immunoglobulin heavy-chain expression, using the Immune Health Atlas (42) as reference (Fig. 3A; Fig. S3A). B-cell subtypes were well represented across 3 donors, and neither RNA quality nor genotyping efficiency differed appreciably across B cell subtypes (Fig. S3B-D). We first evaluated mutant and wild-type cell abundance in transcriptional neighborhoods, agnostic to the cluster annotations. Using miloR (43), we defined neighborhoods on a k-nearest-neighbor graph (k = 50) and estimated local enrichment of mutant cells relative to wild-type cells. Mutant-enriched neighborhoods mapped to transitional and naive B cells, whereas depleted neighborhoods mapped to memory B cells (Fig. 3B). Indeed, relative to memory B cells, the odds of being mutant were greater in transitional (ORs 3.4-28.1) and in naive B cells (ORs 1.4-11.2; Fig. 3C). Through pseudotime trajectory analysis of two clones that met the cell-genotyping threshold (Methods) along the entire differentiation trajectory (F1104Lfs*2; Q1540*), we observed a decline in normalized mutant frequency from the earliest, transitional-rich deciles to the naive B cell-rich deciles (clone mean 1.90 to 0.58; F1104Lfs*2, 1.72 to 0.32; Q1540*, 2.09 to 0.83; Fig. 3D). Transitional B cells are the first B cells to migrate into the peripheral blood from the bone marrow (54,55), suggesting mutant enrichment in this compartment may reflect active output of a mutant progenitor and recently developed B cells. In both tested clones, mutant-cell fractions in transitional B cells matched those in CD14 monocytes (F1104Lfs*2, transitional B cells 33.6% vs CD14 monocytes 37.3%; Q1540*, 9.3% vs 8.3%). Depletion among memory B cells may reflect differences in the timing of memory formation relative to clonal expansion, in activation, in survival, or in germinal center responses (6,7), which could all produce similar patterns. Within the memory compartment, two Donor 4 clones (E178* and T395fs*32) were more frequent in switched than in unswitched memory cells (OR 3.7 and 2.7), although these estimates rested on few mutant cells; no such difference was seen for F1104Lfs*2 or Q1540* (Fig. S3E).

**Fig. 3.**
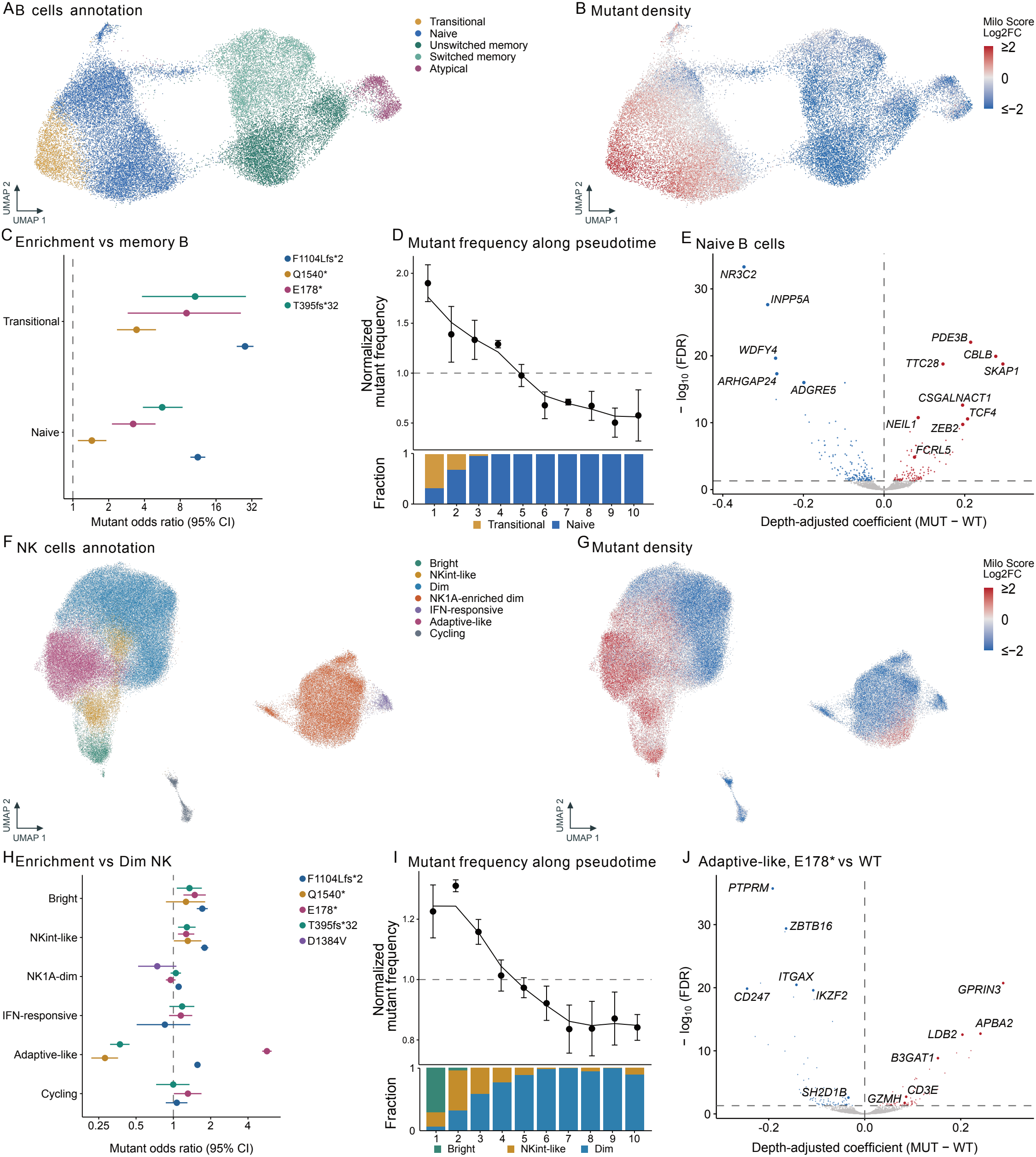
Fine B cell and NK cell states resolve genotype associated heterogeneity. (A) B-cell embedding annotated as transitional, naive, memory and atypical states. (B) Local mutant-to-reference enrichment on the B-cell map, displayed on a log2 scale. (C) Transitional- and naive-versus-memory B-cell odds ratios and 95% confidence intervals for the four displayed allele-defined comparisons; the dashed line marks an odds ratio of one. (D) Normalized mutant-cell frequency through B cell pseudotime, including transitional and naive B cells. Points show the mean +/− s.e.m. across clones, and the line shows a smoothed fit. The dashed line marks the clone’s overall mutant fraction (normalized frequency = 1). Bars beneath show the transitional and naive composition of each pseudotime decile. (E) Differential expression within naive B cells, shown as the difference in mean log-normalized expression and minus log10 adjusted P value. (F) NK-cell embedding annotated as Bright, NKint-like, Dim, NK1A-enriched dim, IFN-responsive, Adaptive-like, and Cycling populations. (G) Local mutant-to-reference enrichment on the NK-cell map. (H) NK-state odds ratios relative to Dim NK and 95% confidence intervals by targeted allele. (I) Normalized mutant-cell frequency through NK cell pseudotime, including Bright, NKint-like, and Dim. Points show the mean +/− s.e.m. across clones, and the line shows a smoothed fit. The dashed line marks the clone’s overall mutant fraction (normalized frequency = 1). Bars beneath show the Bright, NKint-like and Dim composition of each pseudotime decile. (J) Differential expression between E178* and WT adaptive-like NK cells from Donor 4.

We next asked whether mutant and wild-type cells differed transcriptionally within the naive B cell compartment (Fig. 3E). Mutant naive B cells showed altered expression of multiple genes, including upregulation of *CBLB, PDE3B, TCF4*, and *SKAP1* and downregulation of *NR3C2* and *INPP5A* (Fig. 3E). Notably, upregulated genes included *CBLB*, a negative regulator of B-cell receptor signaling and B-cell tolerance (56), and *TCF4*, which encodes the transcription factor E2-2 involved in germinal-center and plasma-cell differentiation (57). Mutant naive B cells also expressed higher levels of ZEB2 (58) and FCRL5 (59), two markers characteristic of atypical/age-associated B cells, whereas canonical naive markers, including IGHM and IL4R, were unchanged. Together, these transcriptional differences indicate that *TET2*-mutant B cells already exhibit altered signaling and differentiation-associated programs within the naive compartment, prior to germinal-center entry.

Then we reclustered 112,929 NK cells and used published marker profiles for human blood NK cells to resolve seven transcriptional states (Fig. 3F and S3F) (60). These included CD56bright-like (“Bright”; 3,707 cells; 835 MUT, 2,451 WT), intermediate-like (“NKint-like”; 8,200 cells; 1,874 MUT, 5,509 WT), CD56dim-like (“Dim”; 49,719 cells; 7,655 MUT, 38,080 WT) and NK1A-enriched dim-like (27,195 cells; 4,657 MUT, 17,495 WT) states. We also observed adaptive-like (21,290 cells; 5,524 MUT, 12,549 WT), interferon-responsive (1,224 cells; 248 MUT, 640 WT) and cycling (1,594 cells; 271 MUT, 1,058 WT) states. These states were relatively well represented across the four donors and did not differ appreciably in RNA complexity metrics or genotyping efficiency (Fig. S3G-I).

We wondered whether the preferential representation of *TET2*-mutant cells in earlier monocyte and B-cell states extended to NK cells. Relative to Dim NK cells, we found that mutant cells were enriched in the Bright state for three of four evaluable variants (ORs 1.35-1.71) and in the NKint-like state for three of four evaluable variants (ORs = 1.27-1.79; BH FDR < 0.05; Fig. 3G,H). Published trajectory analysis places Bright cells ahead of NKint-like cells, which in turn precede Dim cells (60). Consistent with this, along a Bright-to-Dim trajectory, normalized mutant frequency was highest in early deciles and decreased as cells entered the Dim compartment. This was observed for all four tested clones (Fig. 3I).

Adaptive-like cells showed more variable associations, particularly among variants from the same donor. Relative to Dim cells, E178* was strongly enriched in adaptive-like cells (OR = 5.69, 95% CI 5.21-6.21), while T395fs*32 from the same donor was depleted (OR = 0.37, 95% CI 0.31-0.44) (Fig. 3H, Fig. S3J). Human adaptive NK populations can clonally expand following cytomegalovirus exposure and persist durably through sustained epigenetic adaptation (61–63), providing a rationale for examining individual *TET2*-mutant clones within a shared donor environment.

Among adaptive-like NK cells from Donor 4, we compared gene expression between E178*-mutant and *TET2* wild-type cells (Fig. 3J). Within the adaptive-like compartment, E178*-mutant cells expressed less *ZBTB16* and *SH2D1B* and more *B3GAT1* and *GZMH* than wild-type cells. The combination of lower *SH2D1B* and higher *GZMH* expression raises the possibility that mutant and wild-type cells differ in how they respond to receptor stimulation despite sharing an adaptive-like phenotype (62).

Together, these analyses reveal distinct patterns of *TET2*-mutant cell representation across lymphoid populations. Across B and NK cells, mutant cells were over-represented in less mature states, in the same direction as in monocytes. In contrast, representation among long-lived adaptive NK cells within a single donor depended on the specific clone. GoTHaM further identified transcriptional differences between mutant and wild-type cells within defined lymphoid states, demonstrating its ability to resolve both clonal representation and mutation-associated gene expression across heterogeneous immune populations.

### Mutation-directed rolling circle amplification allows for enrichment of a sparsely represented *TET2*-mutant population

We next applied mutation-directed RCA to the *TET2* Q1540*-associated population from Donor 2, whose input VAF of 1.65% falls below the 2% variant-allele-fraction threshold used to define CHIP (Fig. 4A-C). Because the mutant frequency within each lineage is set by clonal abundance rather than by experiment size, recovering a given number of mutant cells from unenriched material requires concurrently sequencing a proportionate excess of wild-type cells. Added throughput thus raises the absolute yield but not the ratio. Enriching for mutant capsules via RCA and flow cytometry provides an approach to change that ratio and yield a mutant-enriched population that can also be carried into assays requiring intact genomic DNA, such as single-cell whole-genome sequencing or DNA methylation profiling (as in Fig. 1N).

**Fig. 4.**
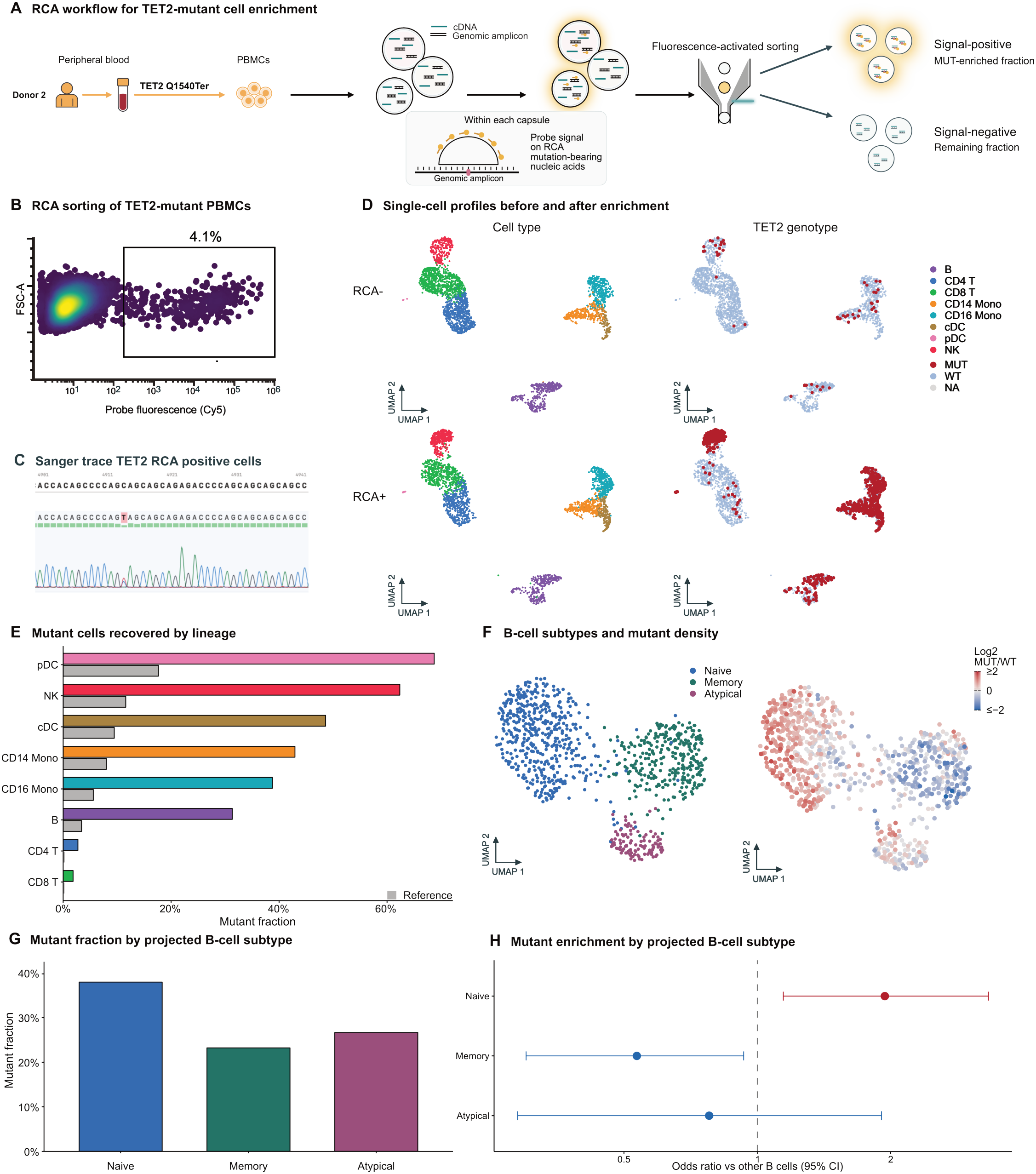
Mutation directed RCA enriches a mutant *TET2*-associated population for state analysis. (A) Workflow for mutation-directed enrichment of *TET2* Q1540*-associated capsules from Donor 2. (B) Forward scatter against probe fluorescence, with the RCA-positive gate containing 4.1% of displayed events. The fluorescence-gate percentage is distinct from both bulk variant allele fraction and post-selection genotype purity. (C) Example Sanger trace of the targeted *TET2* locus from an individually sorted RCA-positive capsule. (D) RCA-negative (top) and RCA-positive (bottom) single-cell embeddings colored by cell identity (left) and targeted genotype (right). (E) Mutant fractions by lineage in the RCA-positive fraction (colored bars) and in a lineage-matched draw from unenriched profiling of the same donor (gray bars). (F) B-cell state annotation (left) and local mutant-density (right) map. (G) Mutant fractions across projected B-cell subtypes. (H) Mutant-enrichment odds ratios and confidence intervals for naive, memory and atypical B-cell comparisons; the dashed line denotes an odds ratio of one. The fluorescence-gate percentage is distinct from both bulk variant allele fraction and post-selection genotype purity

Here, for example, the Q1540*-carrying fraction increased from 3.7% of genotyped cells in the unsorted input (nMUT = 39, nGenotyped = 1,047) to 28.5% of cells in the RCA-positive fraction (nMUT = 744, nGenotyped = 2,608), with reciprocal depletion to 1.9% in the RCA-negative fraction (nMUT = 53, nGenotyped = 2,807). Relative to all non-enriched cells (unsorted input and RCA-negative fraction combined; 92 of 3,854 cells, 2.4%), the RCA-positive fraction was enriched approximately 12-fold for mutant cells (7.7-fold relative to the unsorted input alone and 15-fold relative to the RCA-negative fraction) (Fig. 4D). Obtaining the 744 mutant cells recovered in the positive fraction would have required profiling approximately 20,000 unsorted cells at the pre-sort frequency, ~96% of which would have been wild type.

RNA quality metrics were comparable between sorted and unsorted cells, and we were able to discern several mature immune cell types (Fig. S4A,B). Genotyping efficiency exceeded 99% in all three fractions and ranged from 98.0% to 100% across cell types, and genotyping efficiency remained >= 98% across the cell types shown in Fig. S4E despite variable *TET2* expression (Fig. S4D,E). Together, these findings suggest that selection does not degrade the target gDNA material. Relative to the corresponding lineage-specific fractions in the unenriched Donor 2 library (Methods), mutant fractions in the RCA-positive fraction rose 3.8- to 9.1-fold across myeloid, dendritic, NK, and B lineages, reaching 31.3% in B cells, 38.8-42.9% in monocytes, 48.6% in cDCs, 62.4% in NK cells, and 68.8% in pDCs. Mutant fractions in CD4 and CD8 T cells remained below 3% after enrichment (Fig. 4E). Sorting did not detectably skew lineage recovery: within each genotype, lineage composition was similar across fractions, and in every fraction, mutant cells were drawn predominantly from myeloid, dendritic, NK, and B lineages (Fig. S4C).

We next examined B-cell states in the RCA-enriched sample (Fig. 4F,G and Fig. S4F). Naive B cells were enriched for mutant calls relative to the other states, and memory B cells were depleted. There was no significant association among atypical B cells (Fig. 4H). RCA-enriched profiling of this clone (bulk VAF, 1.65%) recovered the same direction of association between mutant status and naive versus memory B-cell identity observed without enrichment (Fig. 3C, Fig. 4F–H and Fig. S4F).

In summary, mutation-directed sorting enriched mutant cells ~10-fold, recovering from a single sort the mutant yield of ~20,000 unsorted cells, with recovered cells genotyped so that co-sorted wild-type cells serve as matched controls. This makes a sub-CHIP clone accessible as a genotype-resolved population of intact capsules, ready for state-level transcriptomic analysis or for assays that need the cells themselves, such as single-cell whole-genome or methylation sequencing.

## DISCUSSION

Somatic mutations accumulate throughout normal human tissues. Bulk sequencing can detect these mutations, but it does not show which cells carry them or how mutant cells differ from their wild-type neighbors. GoTHaM pairs targeted, multiplexed genotyping from genomic DNA with whole-transcriptome profiling in the same cell at the scale of hundreds of thousands of cells, while enabling genotype-directed sorting to enrich rare clones. Applied to *TET2*-mutant clonal hematopoiesis, it allowed us to compare both the distribution of mutant cells across immune populations and their transcriptional profiles within those populations.

The technical advance in GoTHaM is PCR-based combinatorial indexing of genomic DNA and cDNA within semipermeable capsules. Each round adds a barcode and amplifies both templates, which remain in the capsules through pooling and redistribution. Because every round of indexing is also an amplification, the targeted loci are read deeply: all eight targets were recovered together in 88% of cells in the cell-line benchmark, with dropout behaving as a property of the cell rather than of the locus. In primary blood cells, reading genotype from genomic DNA rather than from transcripts allowed us to call cells at similar efficiency across lineages that differ roughly ten-fold in mean *TET2* expression, including populations in which the gene is poorly expressed.

Human studies of *TET2*-mutant clonal hematopoiesis have genotyped progenitors directly or mature blood cells by proxy. Jakobsen et al. profiled 13,247 cells across 13 donors and recovered approximately 270 *TET2*-mutant cells per patient in three mutant cases (9), while Heimlich et al. followed mutant cells through 66,968 peripheral blood cells from 17 individuals using mitochondrial variants as a surrogate for the *TET2* genotype (10). GoTHaM reads the variant itself in each cell, recovering confident genotypes for 68,273 mutant cells from four donors, including 2,345 mutant pDCs, a population usually too sparse to genotype. Across lineages, the distribution of these cells reproduced the myeloid enrichment and T-cell depletion those studies reported (9,10).

Previous studies found that *TET2*-mutant hematopoietic stem cells show an attenuated response to inflammation, whereas their myeloid progeny can mount a stronger inflammatory response (9,12). Mutant cells were more frequent among CD14 than CD16 monocytes in every clone evaluated (odds ratios 1.16-1.49), and their normalized frequency fell along the CD14-to-CD16 trajectory in all five evaluable clones (Fig. 2G,H). Mutant CD14 monocytes showed higher *IL1B* expression and enrichment of TNFα/NF-κB signaling, whereas mutant CD16 monocytes showed enrichment of interferon-γ response and HLA class II antigen-presentation genes alongside canonical CD14 markers, consistent with the amplified interferon-γ responses reported after *Tet2* loss in murine myeloid cells (47), although the link between circulating and tissue phenotypes will require future matched profiling.

In B cells, mutant cells were more frequent in transitional and naive than in memory B cells (Fig. 3C,D), and mutant naive cells already differed transcriptionally from their wild-type counterparts (Fig. 3E). The difference is therefore present before the memory stage, which is consistent with the impaired germinal-center exit seen in *Tet2*-deficient mice (6,7).

A related pattern emerged in NK cells, where mutant representation declined along the CD56bright-like to CD56dim-like trajectory in all four clones tested (Fig. 3I) and mutant cells were enriched in the Bright and intermediate (NKint-like) states relative to Dim cells in three of four evaluable variants (Fig. 3H). *TET2* mutations have been linked to NK-cell dysfunction in myelodysplastic syndromes, where mutant NK cells show reduced KIR and perforin expression together with genome-wide hypermethylation (64). Our data suggest that *TET2*-mutant NK cells are already perturbed in clonal hematopoiesis, before overt disease, here as a bias toward earlier maturation states.

Across monocytes, B cells and NK cells, mutant cells were overrepresented in the earlier states of each lineage. TET2 catalyzes the demethylation that accompanies terminal differentiation, and its loss expands stem-cell self-renewal while delaying myeloid maturation in mice (65) and impairing germinal-center exit in B cells (6,7). That multiple lineages show a similar effect may suggest a shared mechanism, acting on the ability of cells to mature rather than on each lineage separately.

Mutation-directed sorting addresses a separate problem: most cells profiled from a sample with a rare clone do not carry the mutation of interest. For the *TET2* Q1540* clone, which had a bulk VAF of 1.65%, the mutant fraction among genotyped cells rose from 3.7% in the unsorted input to 28.5% in the RCA-positive fraction. This yielded about 9 times as many mutant B cells as expected from the same donor’s unenriched dataset, assuming the same number of genotyped B cells and the same distribution of B-cell states. Prior nucleic acid-directed sorting methods include FIND-seq, which sorts cells on the presence of a target sequence (35,36), and STAR-FACS, which sorts fixed cells on single-nucleotide variants (37). In both, genotype follows from the sort gate. Unlike these approaches, GoTHaM directly re-sequences the targeted genomic locus after sorting and pairs that genotype call with the single-cell transcriptome, while retaining unfixed, high-molecular-weight genomic DNA inside intact capsules for downstream single-cell genomic or epigenomic assays. Enrichment also brings within reach assays whose per-cell cost makes them prohibitive on unsorted material, where most of the effort falls on wild-type cells: single-cell whole-genome sequencing of sorted capsules supported phylogenetic reconstruction of a *DNMT3A* clone (Fig. 1N). *DNMT3A, TET2* and *ASXL1* mutations often persist during AML remission (66, 67). In a large AML cohort, their persistence was not associated with increased relapse risk (67). The mutation alone does not establish whether the cell carrying it belongs to the leukemic clone or to a preleukemic clone. Joint genotyping and phenotyping in the same cell could help distinguish the two.

GoTHaM has several current limitations. First, we genotyped eight targets at once; larger primer pools of the kind used in hundred-plex amplicon panels, or hybridization capture within the capsule, would widen the panel toward untargeted genotyping. Second, a single sort recovers only part of the clone, and although resequencing each sorted capsule means this costs yield rather than accuracy, recovery should improve with stronger per-capsule signal, through padlock probes tiled across the locus or longer rolling-circle amplification, and with a second round of sorting. Third, reading genotype against phenotype will take further layers, and because the capsules retain unfixed, high-molecular-weight genomic DNA, DNA methylation and chromatin accessibility are the natural next ones.

Every human tissue is a mosaic of somatic clones. GoTHaM genotypes variants directly from genomic DNA, without relying on their expression. In principle, this approach could be applied to coding and noncoding variants, including engineered edits, provided the target locus can be amplified. Scale and mutation-directed sorting bring rare clones within reach, here one at a variant allele frequency of 1.65%, below the threshold that defines CHIP. GoTHaM joins a growing set of single-cell methods developed by our group and others to compare cells carrying somatic mutations with their wild-type neighbors. Together, these methods take us beyond detecting somatic mutations to asking how even rare clones shape the tissues they inhabit.

## ACKNOWLEDGMENTS AND DECLARATIONS

We thank all members of the Landau lab for critical input. We thank Jane Park for outstanding technical support and Henry Rui for operational support. J.P and E.O.E were supported by a Medical Scientist Training Program grant from the National Institute of General Medical Sciences of the National Institutes of Health under award number T32GM152349 to the Weill Cornell/ Rockefeller/Sloan Kettering Tri-Institutional MD-PhD Program. J.P and E.O.E were supported by individual Graduate Hematology Awards from the American Society of Hematology. E.O.E was supported by an F30 Predoctoral Fellowship from the National Heart, Lung, and Blood Institute of the National Institutes of Health under award number F30HL178248. D.A.L. is supported by the Mark Foundation Aspire Award, Vallee Scholar Award, Burroughs Wellcome Fund Career Award for Medical Scientists, the National Institutes of Health Common Fund Somatic Mosaicism Across Human Tissues (UG3NS132139) and the National Human Genome Research Institute, Center of Excellence in Genomic Science (RM1HG01101). J.D.K. was supported by the National Institutes of Health T32 Investigational Cancer Therapeutics Training Program grant (5T32CA009207). I.R. was supported by R50CA293892. This work was made possible by the MacMillan Family Foundation and the MacMillan Center for the Study of the Non-Coding Cancer Genome at the New York Genome Center. Competing interests: D.A.L. is on the Scientific Advisory Board of Veracyte, Ultima Genomics and Montage Bio, consults for 1DER INC, Circadian OS and Immunai and has received prior research funding from 10x Genomics, Ultima Genomics, Oxford Nanopore Technologies and Illumina. D.A.L., I.R., J.P., and M.S. are named inventors on a PCT patent application (PCT/US26/55702) filed by Cornell University directed to certain methods described herein

## METHODS

### Cell lines and controlled mixtures

Human Jurkat, SKM1 and 5637 cells and mouse BaF3 cells were cultured in RPMI 1640 or DMEM medium supplemented with 10% fetal bovine serum and 1% penicillin-streptomycin, with IL-3 added for BaF3 cells. Cultures were routinely tested for mycoplasma contamination. 5637 cells carry *MAPK1* p.Arg79Lys. Species and genotyping mixtures combined cells at equal ratios per cell line. Cell counts and viability were measured immediately before encapsulation using Trypan Blue and an Invitrogen Countess instrument.

### Generation of semipermeable single cell capsules

Cells were encapsulated in semipermeable subnanoliter capsules using the Atrandi Biosciences Semipermeable Capsule Innovator Kit and an Onyx encapsulation instrument. Capsules were 60 µm in diameter for lower-throughput experiments and 30 µm for higher-throughput experiments. Cell concentration and encapsulation conditions were selected to achieve a predicted multiplet rate below 10%. Crosslinking and emulsion breaking followed the manufacturer’s protocol. Capsules were washed three times in PBS then processed immediately. Capsule-handling steps included Atrandi Wash Buffer at 1× to reduce adhesion to tubes and pipette tips.

### Cell lysis and transcriptome recording

Cells were lysed within intact capsules in EZ lysis buffer supplemented with 2.5% Protector RNase Inhibitor for 10 min on ice. Capsules were then washed ten times with 1 mL nuclei wash buffer (10 mM Tris-HCl, pH 7.5, 10 mM NaCl and 3 mM MgCl2 in nuclease-free water), using 30-s centrifugations at 1,000 × g at 4°C. RNA was reverse-transcribed using Maxima H Minus Reverse Transcriptase, a poly-T reverse-transcription primer and a template-switching oligonucleotide (TSO). The reverse-transcription primer introduced a UMI and the initial molecular handle for downstream indexing. For each 110 µL of packed capsules, the reaction contained 134 µL 5× RT buffer, 34.4 µL 10 mM dNTPs, 69 µL 100 µM RT primer, 67 µL 50% PEG 6000 (5% final), 16.5 µL Protector RNase Inhibitor, 11 µL Atrandi Wash Buffer, 13.4 µL 100 µM TSO, 69 µL Maxima H Minus Reverse Transcriptase and 140 µL water, for a total of 664.3 µL. Volumes were scaled in proportion to the number of capsules used in each experiment. Reverse transcription was performed in a Thermomixer at 42°C for 90 min with shaking at 850 rpm, followed by 10 min at 50°C.

After reverse transcription, capsules were washed two times in Tris-HCl, pH 8.0. Nuclear proteins were then digested by adding 30 µL Thermolabile Proteinase K (New England Biolabs; 120 U/mL stock) to 500 µL of capsules in 10 mM Tris-HCl, pH 8.0, with approximately 1% SDS added from a 10% stock. Digestion proceeded for 15 min at 30°C, followed by heat inactivation for 10 min at 55°C. Capsules were washed 12 times in NIB with 1x wash buffer.

A separate template-switching reaction was then performed. Semi Permeable Capsules (SCPs) in Nuclear Isolation Buffer (NIB) (110 µL) were mixed with a reverse transcription master mix containing 33.13 µL of 50% PEG 6000, 44.13 µL of 5× SMART RT buffer, 22 µL of 10 mM dNTPs (each), 4.35 µL of 100 µM TSO, 3.20 µL of nuclease-free water, and 4.14 µL of Wash Buffer (WB). Following thorough mixing, 30 µL of Maxima H Minus Reverse Transcriptase was added immediately before initiating the reverse transcription reaction. The reaction ran at 42°C shaking at 850 RPM on a thermomixer for 90 minutes.

### Targeted genomic amplification

After cDNA preamplification, capsules were washed twelve times in water containing Atrandi Wash Buffer at 1×, diluted from the 50× stock. Genomic loci were amplified from retained DNA using KAPA HotStart 2× polymerase mix. Primer pairs generated amplicons of approximately 500-700 bp. One end carried an overhang for subsequent barcode incorporation, and the other carried a common amplification handle.

For single-target experiments, primers were used at a final concentration of 0.5 µM with 11-12 amplification cycles. For the eight-target panel, primers were used at 0.2 µM with 13 cycles. Cycling consisted of 95°C for 3 min; the indicated number of cycles of 98°C for 20 s, 65°C for 20 s and 72°C for 1 min; and a final extension at 72°C for 1 min. Capsules were then washed five times in water. Lower-plex panels used nested primers to position each variant within the sequence obtained with paired-end 100- or 150-base reads. The eight-target experiment sequenced the 500-700-bp amplicons directly, without nested amplification. Primer sequences and panel composition are provided in Supplementary Table 1.

### PCR-mediated combinatorial indexing

Capsules were indexed through three or four rounds of split-pool PCR. Three rounds were used for lower-throughput experiments, and a fourth round was added for higher-throughput experiments. In each round, capsules were distributed across 36-83 wells containing round-specific barcode primers, amplified for three cycles using the cycling program described for cDNA preamplification, pooled, washed and redistributed. Separate primer pairs amplified cDNA and genomic amplicons, with each primer at a final concentration of 0.5 µM. The final GoTHaM cell barcode comprised the barcode segments incorporated across the rounds used in that experiment. The indexing design was selected to target a barcode-collision rate below 1%. Barcode-primer sequences are provided in Supplementary Table 1.

### Library preparation and sequencing

Indexed products were released using Atrandi Release reagent, purified with a 1.2× AMPure bead cleanup and eluted in water.

For RNA libraries, one-quarter to one-half of the recovered product was used. When needed, an additional three to six amplification cycles preceded tagmentation with Tn5 transposase loaded with a Read 1 adapter. Libraries were then amplified with P7 and Nextera i5 primers.

For genotype libraries, one-twentieth of the cleaned product was used for nested amplification of the targeted loci, except in the eight-target experiment, which was not nested. Products were purified with a 1.8× AMPure bead cleanup and amplified with P7 and Nextera i5 primers. Libraries were quantified using a Qubit dsDNA assay and assessed on a Bioanalyzer or TapeStation. RNA and genotype libraries were sequenced on a NovaSeq X Plus using paired-end 100-base reads. Target RNA sequencing depth was approximately 10,000-40,000 reads per cell, depending on the experiment.

### PBMC *TET2* experiments

Four primary human PBMC samples carrying *TET2* mutations were processed in separate GoTHaM runs. Cells were thawed in a 37°C water bath, washed in FACS buffer and stained with DAPI before sorting to enrich live cells. Approximately 1.6 million cells were loaded per one-hour encapsulation, with approximately 600,000 retained after encapsulation.

RNA and targeted *TET2* libraries were generated from the same capsules. After cDNA preamplification, 2% of the material was used for E-Gel assessment of capture and amplification before indexing.

### Mutation specific padlock probe recognition

Mutation-directed enrichment was performed with or without transcriptome capture, depending on the experiment. Padlock probes were designed with the ligation junction overlapping the mutant nucleotide. The 5′ and 3′ hybridization arms were each 16 bases long, and the probe included an RCA backbone and reporter-binding sequence. HiFi Taq DNA Ligase (New England Biolabs) was used to favor ligation on the matched mutant template and suppress ligation across the wild-type mismatch. Padlock and reporter sequences are provided in Supplementary Table 1.

Padlock probes were added at 2 µM in hybridization buffer containing 20% formamide and 2× SSC. Samples were cooled from 95°C to 23°C at 1°C/min. For experiments without RNA capture, encapsulated cells were lysed and the target was amplified for 19 PCR cycles before padlock recognition. For joint genotype-transcriptome experiments, RNA recording, targeted amplification and combinatorial indexing preceded the RCA procedure.

### Padlock ligation and rolling circle amplification

For ligation, capsules were washed three times in water, resuspended in 86 µL water and combined with 14 µL master mix containing 10 µL 10× HiFi Taq DNA Ligase Buffer and 4 µL HiFi Taq DNA Ligase, for a final volume of 100 µL. Reaction volumes were scaled according to the volume of capsules used in each experiment. Samples were incubated for 30 min at 55-62°C, depending on the probe, with shaking at 1,000 rpm.

After ligation, capsules were washed five times in hybridization buffer. The RCA primer was hybridized to the ligated product by incubation with 1 µM RCA primer in hybridization buffer for 1 h at room temperature with shaking at 1,000 rpm. Capsules were then washed five times in water.

Capsules were resuspended in 60 µL water, and a 40 µL master mix containing 10 µL Phi29 DNA polymerase (New England Biolabs, 10,000 U/mL), 10 µL 10× Phi29 buffer, 10 µL 10 mM dNTPs and 10 µL 50% glycerol was added, for a final volume of 100 µL. Reaction volumes were scaled according to the volume of capsules used in each experiment. Samples were incubated overnight at 30°C with shaking at 1,000 rpm.

### Fluorescent detection and capsule sorting

Following RCA, capsules were washed three times in hybridization buffer. Fluorescent probe hybridization was performed in a 100 µL reaction containing 0.5 µM Cy5-labeled fluorescent probe. Samples were incubated at room temperature for 1-1.5 h with shaking at 1,000 rpm, protected from light. Capsules were washed five times in 10 mM Tris-HCl and 150 mM NaCl and resuspended in 500 µL water containing 1× Atrandi Wash Buffer before flow cytometry.

Capsules were analyzed on a BD FACSAria. Propidium iodide was used at 50 ng/mL to identify DNA-containing capsules. RCA-positive and RCA-negative gates were defined using wild-type, mutant, no-padlock and no-ligase controls. Debris and aggregates were excluded using scatter and fluorescence width. Fractions were collected in bulk or into 96-well plates containing water with 1× Atrandi Wash Buffer, and an aliquot of unsorted input was retained.

### Sanger sequencing

For Sanger analysis, single probe-positive capsules were sorted into individual wells. Capsules were dissolved with Atrandi Release Buffer and products purified using a 1.8× AMPure bead cleanup. Nested PCR around the *TET2* variant was performed for 30 cycles using KAPA HotStart 2× polymerase mix and nested primers, followed by sequencing with either the forward or reverse primer. Traces were aligned in Benchling, and mutant calls were based on the variant-position peak relative to the reference nucleotide.

### Post-sort genomic and transcriptomic libraries

RNA-derived and targeted-genomic products from each sorted fraction were converted into sequencing libraries while preserving the pre-existing GoTHaM barcode. Library preparation was the same as described above for GoTHaM.

### Mutation-directed enrichment and single-cell whole-genome sequencing of DNMT3A-mutant cells

PBMCs from patient AL97, carrying DNMT3A p.R598* (chr2:25,244,214 G>A, GRCh38; bulk VAF 4.36%), were encapsulated and labeled with an R598*-specific padlock probe followed by RCA and Cy5 reporter hybridization, as described above. DNA and RNA from each capsule were amplified by primary template-directed amplification as described. DNA libraries were sequenced as single-end reads on an Ultima Genomics UG100 (Solaris v1 chemistry). Base calling was performed on-instrument (sammer v5.4.1.7), adapter sequences were trimmed with Trimmer (v2.3.4), and reads were demultiplexed by sample barcode with demux (v1.5.5). Reads were aligned to GRCh38 (Broad hg38 bundle, including ALT contigs) with the Ultima Aligner (UA v3.0.6), then coordinate-sorted and written to CRAM with sorter (v1.5.5). CRAM files were merged per cell with samtools (v1.19), and duplicates were marked with GATK MarkDuplicates.

Variants were called in each cell with NVIDIA Parabricks DeepVariant (v4.1.2; Ultima model v1.2) in gVCF mode within the smartpta pipeline, joint-genotyped across cells with GLnexus (UG-specific configuration), and annotated with ANNOVAR. Somatic variants were selected as described with a modified Sequoia workflow incorporating treemut: after removing variants with QUAL < 20, putative germline variants (dbSNP150, outgroup-mapped, germline q-value > 0.00005), variants recurrent in reference donors, and variants with mean depth ≥30, variants with rho > 0.5 (novel) or > 0.65 (dbSNP) were retained. SNVs detected in at least two cells, with mean depth >5 and genotypes missing in no more than half of cells, were retained as candidates (160,749 SNVs).

### Site selection for phylogenetic inference

Because most candidate sites shared by few cells were not reproducible, candidates were filtered further using rules that do not use DNMT3A genotype. We kept autosomal SNVs and removed those with a population allele frequency of 0.1% or higher in gnomAD. A cell was counted as carrying a variant if it had at least 3 variant reads and a variant allele fraction of at least 0.2, and sites carried by at least 3 cells were retained (14,373 SNVs).

### Tree inference and support

A maximum-likelihood tree was inferred with CellPhy (RAxML-NG v0.9.4, CellPhy branch) under the GT16+FO+E model, using per-cell genotype likelihoods from the VCF (likelihood epsilon 0.1). Branch support was estimated from 100 non-parametric bootstrap replicates and summarized as transfer bootstrap expectation. To calibrate support, the TBE of 2,000 randomly chosen groups of six cells was computed on the same replicates (median 9%, 95th percentile 20%). The tree is unrooted; for display it was rooted on the branch separating the R598*-positive cells and drawn as a cladogram, with node circles scaled to TBE.

### GoTHaM genotyping data processing

GoTHaM sequencing data were processed using a custom Nextflow pipeline (68). Paired-end reads were filtered with fastp (69), followed by barcode and UMI extraction using splitcode (v0.31.6) (70) with library-specific configurations and barcode whitelists. Barcode correction allowed up to one mismatch, and barcodes supported by fewer than 10 reads were discarded. Reads were aligned to GRCh38 with BWA-MEM (71), excluding secondary and supplementary alignments. The resulting BAM files were sorted, indexed, and filtered by retained cell barcodes.

Cell-line variants were genotyped at their documented positions; for *TET2* variants, exact genomic alleles were obtained by calling variants within the targeted regions from the pooled reads of each sample using LoFreq (72) after Viterbi realignment and indel quality annotation, followed by BCFtools filtering (73). Per-cell reference and alternate allele counts at the resulting positions were obtained using a modified version of Vartrix with coverage-based allele scoring, with coverage capped to 500 reads per cell per locus. Allele-count matrices were stored in AnnData format and matched to the corresponding scRNA-seq data by cell barcode.

### Single-cell genotype assignment

Single-cell genotypes were determined from Vartrix reference (REF) and alternate (ALT) allele counts, with the single-cell mutant read fraction calculated as ALT/(REF + ALT).

For the cell-line mixing experiment, a minimum of four reads was required for genotype assignment. Cells with ≥3 ALT reads were classified as mutant (MUT) if mutant read fraction ≥ 0.90 or heterozygous (HET) if 0.05 ≤ mutant read fraction < 0.90. Cells meeting the depth threshold but neither variant-positive criterion were classified as wild-type (WT); those with insufficient coverage were left uncalled. At the *JAK2* locus, ≥4 supporting reads were required for a WT call. Genotyping accuracy was evaluated against the known cell-line genotypes. RNA quality metrics of cells genotyped at all eight targets were compared with those of cells genotyped at fewer targets (0–7) within each cell line using two-sided Wilcoxon rank-sum tests, with Benjamini–Hochberg correction across comparisons.

For the *TET2* peripheral blood samples, genotypes were first assigned at each targeted locus from the pipeline output REF and ALT counts. Cells with fewer than 10 total reads at a locus were not called. Among the remaining cells, a locus was called mutant (MUT) if it had ≥10 ALT reads and a mutant read fraction ≥0.10, and wild-type (WT) if it had ≥10 REF reads and a mutant read fraction <0.05; cells meeting neither criterion were classified as ambiguous. Locus calls were combined into a cell-level *TET2* genotype. For donors with a single targeted mutation, the cell-level genotype was the locus call. For Donor 4, who carried three mutations, a cell was classified as MUT if exactly one locus was called mutant, as WT only if all three loci were called WT, and as multimutant if two or more loci were called mutant. Multimutant and unresolved cells were excluded from downstream analyses, and locus-specific analyses used only locus calls concordant with the cell-level genotype, so that WT reference cells from Donor 4 were WT at all three loci. The mutant-cell fraction (MCF) of a population was defined as MUT/(MUT + WT) among confidently genotyped cells.

### Single-cell RNA sequencing data processing

Paired-end scRNA-seq data were processed using a Nextflow pipeline incorporating FastQC, splitcode (v0.31.6), and STARsolo (v2.7.11b) (74). Reads were aligned to GRCh38 using STARsolo in CB_UMI_Complex mode to accommodate the GoTHaM barcode structure, consisting of three eight-nucleotide barcode segments (BC3, BC2, BC1) and a ten-nucleotide UMI. Barcode correction allowed one mismatch against predefined whitelists, and UMIs were deduplicated using 1MM_Directional_UMItools. Gene counts were generated from uniquely mapped exonic and intronic reads (GeneFull).

### Single-cell RNA-seq platform benchmarking

Raw sequencing data for the comparator platforms were obtained from a study that profiled standardized PBMCs across commercial single-cell transcriptomics kits (41) as well as the study reporting the development of CapSeq (31). To ensure that differences between platforms reflected chemistry rather than processing, all comparator FASTQs were initially reprocessed from raw reads through the identical processing pipeline as applied to our own GoTHaM libraries; no processed counts matrices from the original study were used.

Then, to compare transcriptome capture across platforms at matched sequencing depth, raw FASTQ files were downsampled to a series of target read depths per cell (500-30,000). For each sample, the target total read count was computed as the per-cell target multiplied by the number of STARsolo-called cells, and reads were sampled from paired R1/R2 FASTQs using seqkit sample (v2.9.0) (75) with a fixed seed (100) in two-pass mode.

Downsampled reads were again processed through the GoTHaM pipeline with platform-specific barcode whitelists, adapter sequences, and barcode/UMI positions. GeneFull counts were used for all comparisons. Cells were defined once, from the STARsolo filtered barcode list of the corresponding full-depth run, and the same barcode set was applied at every downsampled depth. Cell calling is therefore held constant across depths and platforms, so differences in UMI and gene counts reflect molecular capture rather than differences in cell calling.

Per-cell UMI (nCount_RNA) and gene (nFeature_RNA) counts were summarised before doublet removal and QC filtering, so that all platforms are compared on the same unfiltered cell set. For each platform, the replicate with the highest median UMI count — ties broken by median gene count — was selected for display. Panel S2B shows the distribution of per-cell UMIs and genes at a target depth of 20,000 reads per cell, on a log scale.

### Single-cell integration and annotation

STARsolo count matrices were imported into Seurat (v5), and RNA barcodes were mapped to their corresponding GoTHaM DNA barcodes. Doublets were removed using scDblFinder (76). Cells with 1,000–30,000 UMIs, 200– 10,000 detected genes, ≤15% mitochondrial reads, and ≤50% ribosomal reads were retained. Samples containing fewer than 50 cells after filtering were excluded.

Datasets were merged and log-normalized with a scale factor of 10,000. The 3,000 most variable genes were identified using VST, excluding mitochondrial, ribosomal, immunoglobulin, T-cell receptor, selected sex-linked, and other technical transcripts. PCA was performed on scaled expression values using 50 components. The first 30 PCs were used for Harmony integration (77) with dataset identity as the batch variable, followed by UMAP and shared nearest-neighbor clustering (resolution 1.0). Cell types were initially annotated using CellTypist (78) and the AIFI PBMC reference models (L1–L3). Broad lineage assignments were based on the predominant L1 prediction within each Seurat cluster and refined using canonical marker expression and higher-resolution AIFI annotations. Major lineages were subsequently reclustered and manually annotated, with ambiguous or mixed-lineage clusters excluded from lineage-specific analyses.

Differential expression and gene set enrichment

### Differential expression between *TET2*-mutant and WT cells

was tested within each annotated population using DiffLMM (Gotcha) (29), a per-gene linear mixed model with a random intercept for dataset. We additionally included scaled log(1 + UMI count) as a fixed effect to account for sequencing depth. The genotype effect was tested by likelihood-ratio test, and the fitted genotype coefficient (the adjusted difference in mean log-normalized expression) is reported as the effect size. Mutant cells across all targeted loci were pooled. Analyses included populations with at least two datasets containing ≥20 mutant and ≥20 WT cells. Genes detected in ≥5% of mutant or WT cells were tested, excluding mitochondrial, ribosomal-protein and unannotated transcripts. P values were adjusted within each population using the Benjamini–Hochberg method (FDR <0.05).

Gene set enrichment analysis was completed using fgseaMultilevel (79) and MSigDB Hallmark gene sets (80) obtained through msigdbr. Genes were ranked by signed −log10(p value), with direction determined by the differential expression fitted coefficient. Gene sets containing 10–500 genes were tested, and pathways with FDR <0.05 were considered significant. Positive normalized enrichment scores indicated enrichment in mutant cells, while negative scores indicated enrichment in WT cells.

### Differential abundance of mutant cells

Differential abundance of mutant and WT cells was tested with miloR (43) using all confidently genotyped cells, either across the whole cohort or within the B-cell and NK-cell lineages. Datasets with <20 cells of either genotype were excluded. A k-nearest-neighbor graph (k = 50) was built on the first 25 Harmony dimensions, refined neighborhoods were sampled from 2.5% of cells, and counts per dataset and genotype were tested with the design ~ dataset + genotype (spatial FDR <0.05). For display, each genotyped cell was assigned the mean log fold change of the neighborhoods containing it. For cells in which at least half of these neighborhoods were significant, only the significant neighborhoods were averaged. All remaining cells, including those without a genotype call, took the mean value of their 10 nearest genotyped cells in Harmony space. Neighborhood graphs show each neighborhood at the mean UMAP position of its cells, sized by cell number. Edges join neighborhoods sharing ≥10 cells.

### Mutant density maps

To show where mutant cells concentrate on lineage UMAPs, two-dimensional kernel density estimates were computed separately for mutant and WT cells (MASS::kde2d; 175 × 175 grid; bandwidth 0.6 × the normal-reference bandwidth). Each density was normalized to sum to one, and maps show log2(mutant density/WT density). Grid points where the density of all cells was below 12% of its maximum were masked.

### Pseudotime

Monocyte, B-cell and NK-cell trajectories were inferred with Palantir (v1.4.6) (81) from the first 25 Harmony dimensions of each lineage’s integrated embedding, using 12 diffusion components, 30 nearest neighbors, 500 waypoints, and a fixed random seed. The monocyte trajectory included CD14 and CD16 monocytes (137,604 cells), and the B-cell trajectory included transitional and naive B cells (20,223 cells). The NK-cell trajectory included Bright, NKint-like, and Dim NK cells (61,626 cells); other NK subtypes were excluded. The start cell was the cell nearest the median Harmony coordinates of the earliest state: CD14 monocytes, transitional B cells, and Bright NK cells, respectively. A single trajectory was fitted per lineage across all donors, and cells were then binned into pseudotime deciles within each donor. Clones with at least 20 mutant and 20 wildtype cells in the trajectory were evaluated, and for each clone the mutant fraction in each decile was expressed relative to that clone’s mutant fraction across all genotyped cells in the trajectory. A clone was included in the summary only if every decile contained >=20 genotyped cells and >=20 expected mutant cells, leaving five clones for monocytes, two for B cells and four for NK cells. Values are shown as the mean ± s.e.m. across included clones, with a Gaussian-smoothed mean (σ = 0.85 deciles). Composition bars show the state composition of each decile, averaged across donors.

### Cell-type-specific mutant enrichment

The distribution of *TET2*-mutant cells across immune lineages was assessed separately for each donor and mutation. Within each genotype, the proportion of cells assigned to a given lineage was calculated relative to all callable cells of that genotype. Mutant enrichment was expressed as the ratio of mutant to WT lineage frequencies. Estimates were averaged across donor–mutation combinations with equal weighting, and standard errors were calculated across combinations.

### Moran’s I analysis

Moran’s I was used to assess whether *TET2*-mutant cells clustered within transcriptional neighborhoods. Analyses were performed separately for each dataset and cell type, considering both pooled *TET2* status and individual mutations. Groups with fewer than 30 mutant or 30 WT cells were excluded.

For each group, a directed k-nearest-neighbor graph (k = 30) was constructed from the first 30 Harmony dimensions, excluding self-neighbors. Genotype was encoded as a binary variable (mutant = 1, WT = 0). Significance was determined from 999 permutations of genotype labels within each group, preserving genotype frequencies and graph structure. One-sided empirical p values were calculated with a pseudocount of one and adjusted using the Benjamini–Hochberg method. Estimates were summarized across datasets without pooling neighborhood graphs.

### B-cell and NK-cell subpopulation enrichment

Enrichment of individual *TET2* mutations within B-cell and NK-cell subpopulations was evaluated separately by dataset using two-sided Fisher’s exact tests. Only confidently genotyped cells were included, and WT reference cells from samples with multiple mutations were required to have WT calls at all targeted loci.

For each subpopulation, mutant and WT counts were compared against the specified reference populations using 2 × 2 contingency tables. Odds ratios, 95% confidence intervals, and p values were calculated, with Benjamini–Hochberg correction for multiple testing. For analyses spanning multiple datasets, Cochran–Mantel–Haenszel tests were used to obtain dataset-stratified common odds ratios. Pairwise comparisons between selected subpopulations were performed using Fisher’s exact or Cochran–Mantel–Haenszel tests, depending on the number of datasets.

### RCA enrichment and sorting performance

Enrichment of *TET2* Q1540*-mutant cells following rolling-circle amplification (RCA) sorting was assessed across unsorted input (No RCA), RCA-negative (RCAneg), and RCA-positive (RCApos) fractions. Mutant fractions were calculated among confidently genotyped cells, and fold enrichment was calculated relative to the specified reference fractions.

To compare sorted cells with unenriched profiling of the same donor, we used a Donor 2 library from the main peripheral blood dataset (42,227 genotyped cells, 2,186 mutant). Cells in both datasets were annotated. For each lineage, the reference mutant fraction was the expected mutant fraction of a random draw from the main library matched in size to the number of genotyped RCApos cells of that lineage.

---

**Figure S1.**
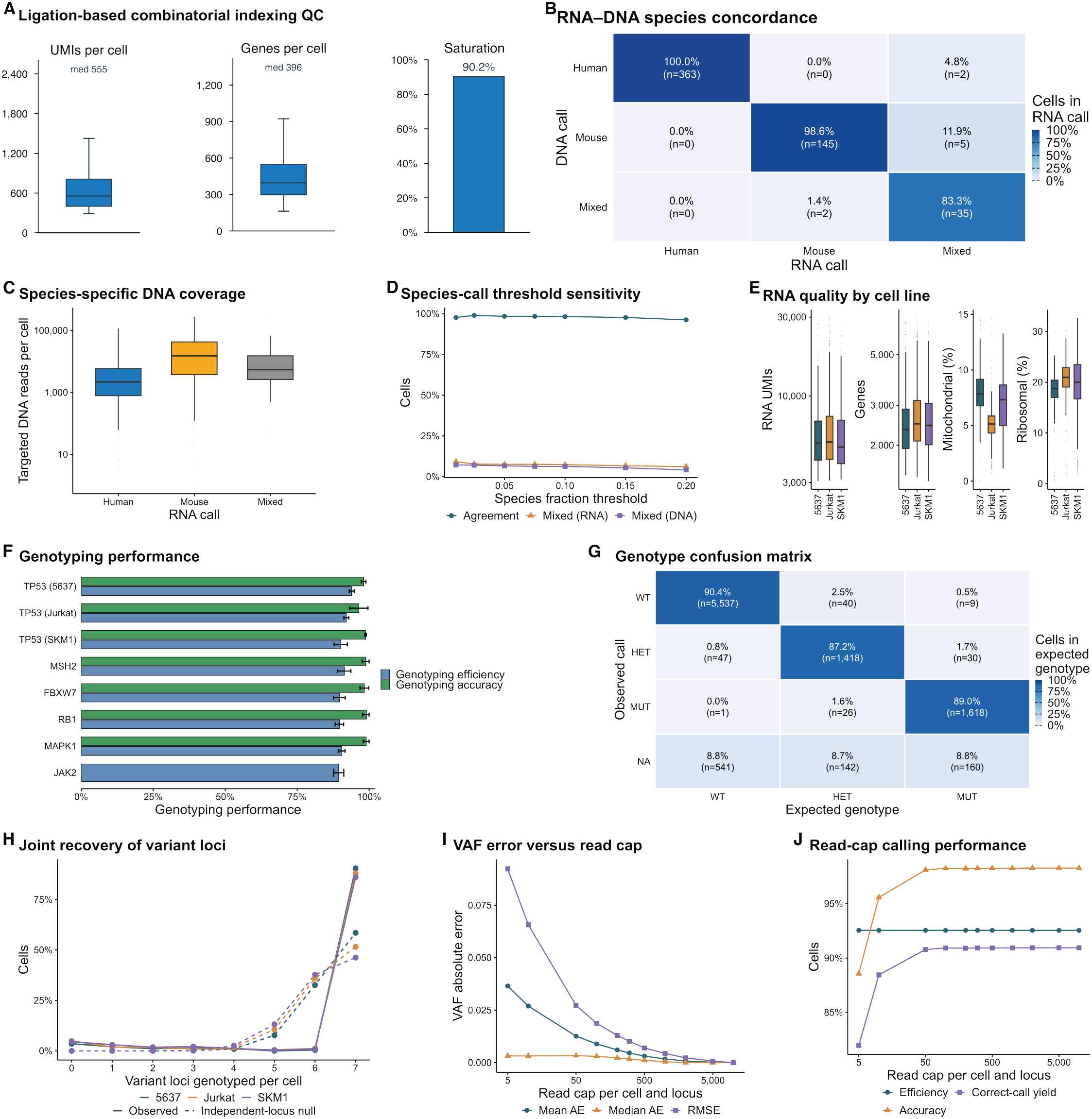
RNA and DNA assignment and multiplexed genotyping performance. (A) Transcriptome quality after ligation-based combinatorial indexing with targeted genotyping: median 555 RNA unique molecular identifiers (UMIs) and 396 genes per cell, and 90.2% sequencing saturation. (B) Concordance between RNA- and DNA-based species assignments in the human OCI-AML3 and mouse BaF3 mixture. Columns indicate RNA assignments and rows indicate DNA assignments. Percentages are calculated within each RNA category; counts are shown in parentheses. (C) Targeted DNA read counts at human *FBXW7* and mouse *Gulo*, grouped by RNA species assignment. The read-count axis is logarithmic. (D) Fractions of mixed-species RNA and DNA assignments and RNA–DNA agreement across minor-species fraction thresholds. The dashed line marks a 5% threshold. (E) Distributions of RNA counts, detected genes, mitochondrial reads and ribosomal reads in 5637, Jurkat and SKM1 cells. RNA counts and detected genes are shown on log10 scales. (F) Genotyping efficiency and accuracy across the targeted loci. Bars and error bars indicate the mean and standard deviation across cell lines; symbols identify the individual cell lines. *JAK2* is a wild-type coverage control and is assessed by the fraction with at least four reads, without a corresponding accuracy estimate. (G) Expected-versus-observed genotype confusion matrix. Columns indicate expected heterozygous (HET), mutant (MUT) or wild-type (WT) genotypes; rows indicate observed calls, including unavailable calls (NA). Counts and percentages are reported within each expected-genotype column. (H) Number of the seven variant loci genotyped in each cell, shown separately for 5637, Jurkat and SKM1. Observed distributions are compared with an independent-locus null. The *JAK2* coverage control is excluded from this seven-locus summary. (I) Alternate allele read fraction error across VarTrix read caps, relative to the estimate at a cap of 10,000 reads. Mean absolute error (MAE), median absolute error and root mean squared error (RMSE) are shown. (J) Exact genotype accuracy among called observations and exact correct-call yield across read caps. The displayed calling thresholds are total read depth (DP) ≥4, alternate reads (ALT) ≥3, heterozygous allele fraction ≥5% and mutant allele fraction ≥90%.

**Figure S2.**
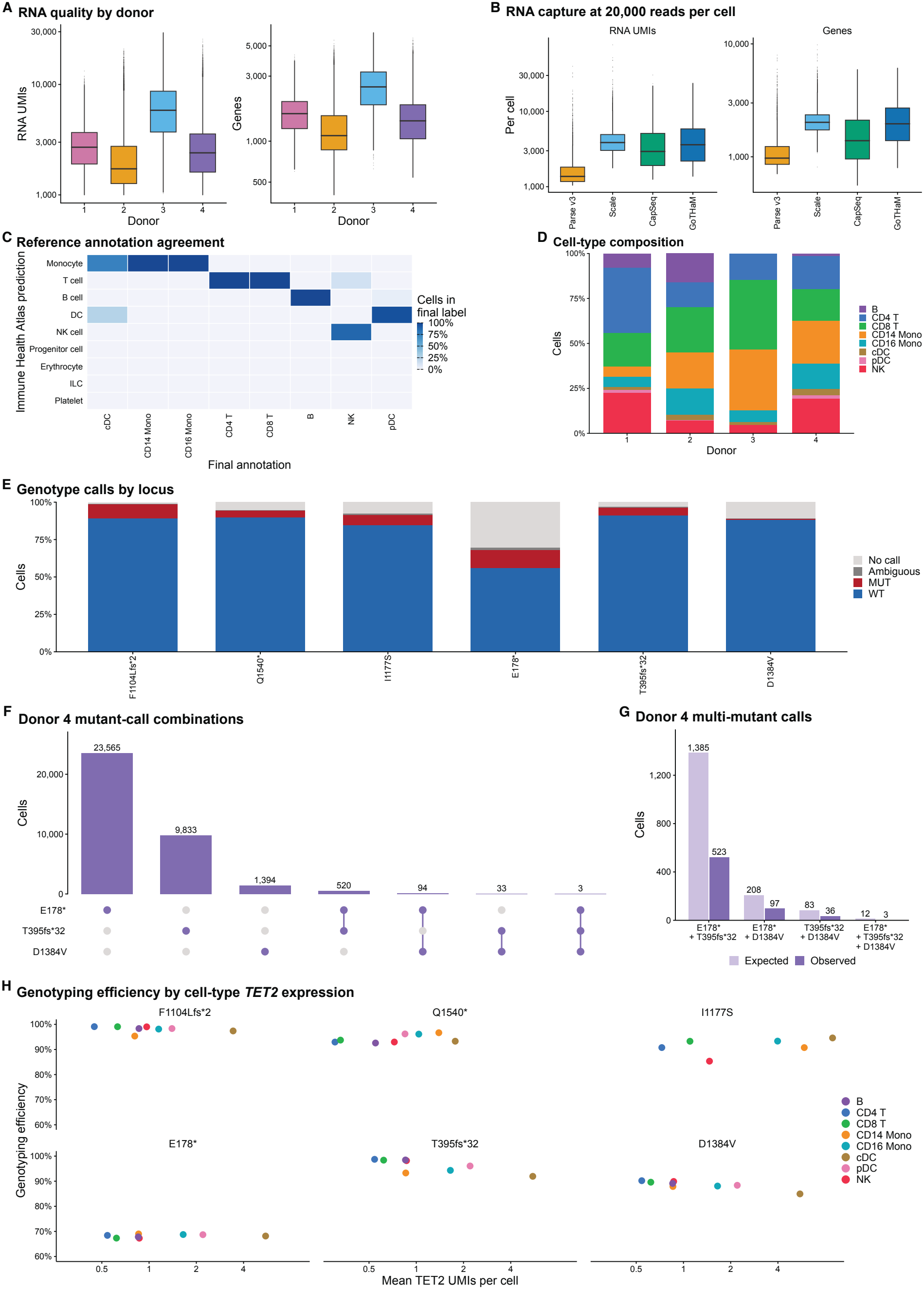
Transcriptome quality and *TET2* genotype recovery across donors. (A) Distributions of RNA UMIs, detected genes, mitochondrial RNA and ribosomal RNA across the donor datasets. (B) RNA benchmarking showing RNA UMIs and detected genes per cell for Parse v3, Scale, CapSeq, and GoTHaM, each downsampled to 20,000 reads per cell (one representative replicate per method, before QC and doublet filtering). (C) Correspondence between AIFI level-1 predicted annotations and the final cell-type assignments. Color indicates the fraction of each final cell type assigned to each reference category. (D) Proportions of CD14 monocytes, CD16 monocytes, conventional dendritic cells (cDCs), plasmacytoid dendritic cells (pDCs), natural killer (NK) cells, B cells, CD4 T cells and CD8 T cells in each donor. (E) Locus-specific genotype-call composition among eligible cells. Donors 1–4 carry *TET2* F1104Lfs* 2, Q1540*, I1177S and E178*/T395fs*32/D1384V, respectively. Wild-type (WT), mutant (MUT), ambiguous and no-call categories are shown separately. (F) UpSet plot of observed *TET2* mutation intersections in Donor 4. Connected dots identify the exact mutation combination represented by each bar. Cell counts are shown above the bars. (G) Observed double-mutant cell counts for the three pairs of Donor 4 *TET2* variants, compared with expected counts under independence of mutation calls among jointly genotyped cells. (H) Genotyping efficiency (fraction of assayed cells with a MUT or WT call) by mean *TET2* expression across cell types.

**Figure S3.**
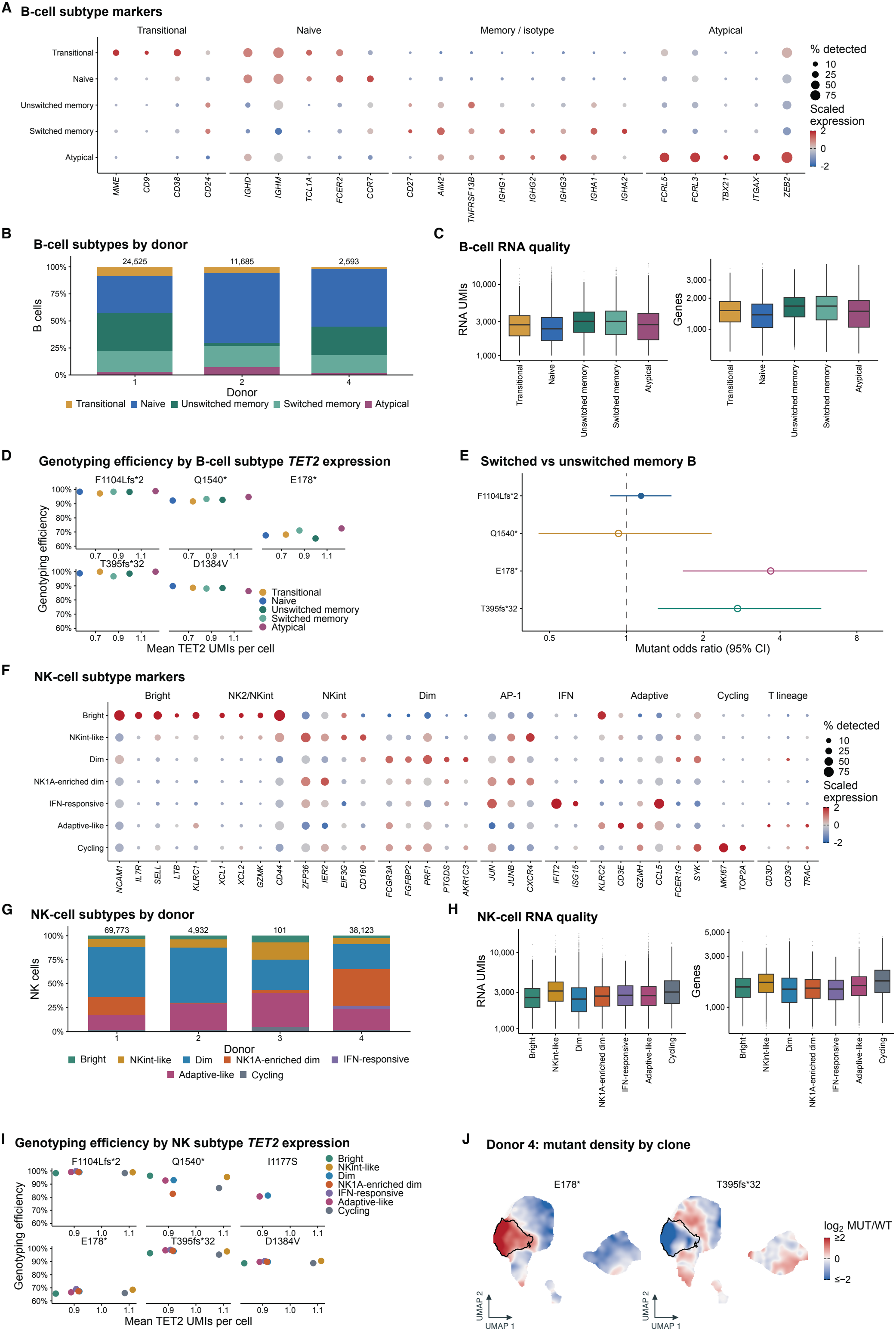
B cell states, genotyping efficiency, mutant distribution, and within-memory *TET2* associations. (A) Expression of marker genes used to characterize transitional, naive, unswitched memory, switched memory and atypical B cells. Genes are grouped by transitional identity, naive identity, memory identity and immunoglobulin isotype, as well as atypical identity. Dot size indicates the percentage of cells expressing each gene, and color indicates average expression on the displayed scale. (B) B-cell subtype composition within each donor; n gives the total number of B cells. Donor 3 contributed no B cells. (C) Distributions of RNA UMI counts and detected genes across B-cell states. (D) Genotyping efficiency (percentage of assayed cells with a MUT or WT call) for each B-cell subtype and *TET2* variant. Combinations with fewer than 20 assayed cells are left blank. (E) Odds ratios for *TET2* mutant enrichment in switched-memory relative to unswitched-memory B cells for each evaluable *TET2* clone. Odds computed by Fisher’s exact test. Horizontal intervals indicate 95% confidence intervals; the dashed line marks an odds ratio of one. Filled symbols: >= 20 mutant cells in both groups. Open symbols: 5-19 mutant cells in the smaller group. (F) Expression of marker genes used to characterize NK-cell subtypes, including Bright, NKint-like, Dim, NK1A-enriched dim, IFN-responsive, adaptive-like, and cycling. Genes are grouped by cell type identity and state programs. Dot size indicates the percentage of cells expressing each gene, and color indicates average expression on the displayed scale. (G) NK-cell subtype composition within each donor; n gives the total number of NK cells. (H) Distributions of RNA UMI counts and detected genes across NK-cell states. (I) Genotyping efficiency (percentage of assayed cells with a MUT or WT call) for each NK-cell subtype and TET2 variant. Combinations with fewer than 20 assayed cells are left blank. (J) Kernel-density ratio of mutant to wild-type cells (log2 MUT/WT) on the NK UMAP for the two main Donor 4 clones, E178* and T395fs*32. The black outline marks the adaptive-like NK region. Grid points with low overall cell density are masked.

**Figure S4.**
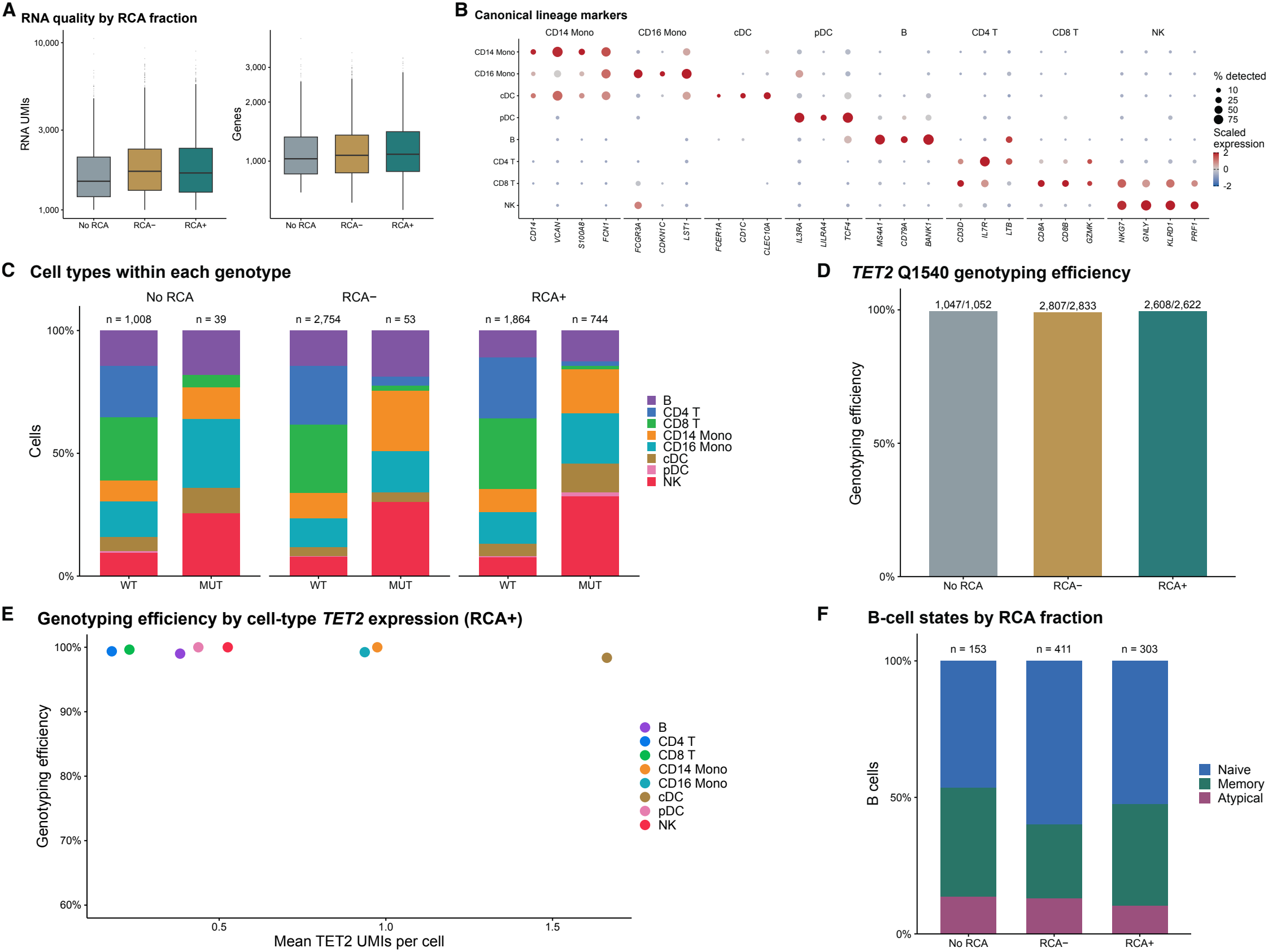
RNA quality and genotype associations after mutation directed enrichment. (A) RNA UMI, detected genes, and mitochondrial RNA and ribosomal RNA distributions in the unsorted (No RCA), RCA-negative, and RCA-positive fractions. Values are trimmed to the 1st-99th percentiles for display. RCA, rolling-circle amplification. (B) Canonical lineage-marker expression across CD14 monocytes, CD16 monocytes, conventional dendritic cells (cDCs), plasmacytoid dendritic cells (pDCs), B cells, CD4 T cells, CD8 T cells, and natural killer (NK) cells. Dot size indicates the percentage of expressing cells and color indicates mean expression on the displayed scale. (C) Lineage composition of *TET2* wild-type (WT) and Q1540* mutant (MUT) cells within each fraction; n gives genotyped cells per group. (D) *TET2* genotyping efficiency by RCA fraction. Labels report callable cells over total cells. (E) Genotyping efficiency (percentage of assayed cells with a MUT or WT call) for each cell type relative to mean *TET2* expression. (F) B-cell state composition (naive, memory, atypical) in each fraction; n gives B cells per fraction.

